# Alignment of embedding spaces using linear transformation to enable multi-modal cancer data projection

**DOI:** 10.64898/2026.12.16.774647

**Authors:** Kaden Coulter, Pranav Kolluri, Anish Dulal, Xubo Song, Jake Searcy, Kyle Ellrott

## Abstract

Machine learning models such as neural networks that encode high-dimensional data into compact embedding spaces enable complex biological information to be represented in a lower-dimensional and more tractable form. Autoencoders have been shown to learn encoder/decoder pairs that map transcriptomic measurements into latent representations while preserving the key biological signal. Because each autoencoder-based embedding space depends on the specific training data and on the random initialization of the network weights, the latent patterns discovered in one model are likely not directly transferable to another. In this work, we show that, despite this inherent variability, it is possible to learn deterministic transformations that map one autoencoder embedding space onto another. We leverage alignment transforms composed of orthogonal rotation, scaling, and translation, preserving relative distances and angles between points in the latent space to construct an autoencoder-based framework that simultaneously performs alignment, batch correction and signal imputation across disparate omics modalities. The approach is validated on publicly available multi-platform transcriptomic datasets, where transformed embeddings are shown to reduce batch-specific variance while maintaining or improving downstream predictive performance relative to conventional batch-correction techniques. These results suggest that inter-embedding mappings based on orthonormal rotations provide a principled, generalizable strategy for harmonizing heterogeneous high-dimensional biological data.

## Introduction

Embedding techniques have emerged as a robust approach for reducing the dimensionality of omics datasets, compressing highly correlated features, such as the coordinated activation or repression of genes within a biological pathway, into a handful of latent variables or principal components^1,2^. Because the mapping from the original high-dimensional space to the latent space is learned by stochastic optimization, the specific alignment of biological concepts to particular latent dimensions is non-deterministic. Multiple training runs on the same cohort, initiated with different model initializations (i.e. random seeds) or presented with a different permutation of the samples, typically produce embeddings in which the same biological signal is associated with distinct latent axes. If such variability is inherent to the embedding process, then a major question would be if it is possible to align one embedding space with another, thereby defining a transform that maps data from one representation to another.

The idea of aligning latent spaces across different modalities is well established in natural-language processing, where bilingual word embeddings are matched through a shared dictionary of translation pairs (e.g., mapping English to French^3–5^). The alignment is usually achieved by learning a linear mapping that minimizes the distance between a subset of corresponding word embedding vectors, called anchors, used for alignment^6^. In the context of multi-omics, a similar strategy could be employed to bridge embeddings derived from distinct data types (RNA-seq, microarray, proteomics, etc.). Autoencoders (AEs) provide a convenient framework for this purpose: the component encoder projects high-dimensional data into the latent space, while the decoder reconstructs the original data from latent codes. By learning an inter-embedding transform and applying it to the latent codes produced by one AE, we can feed the transformed codes into the decoder of a second AE trained on a different modality. This pipeline would effectively translate an RNA-seq sample into the “microarray space” or, more ambitiously, into protein abundance space, as illustrated schematically in Figure 1.

**Figure 1:**
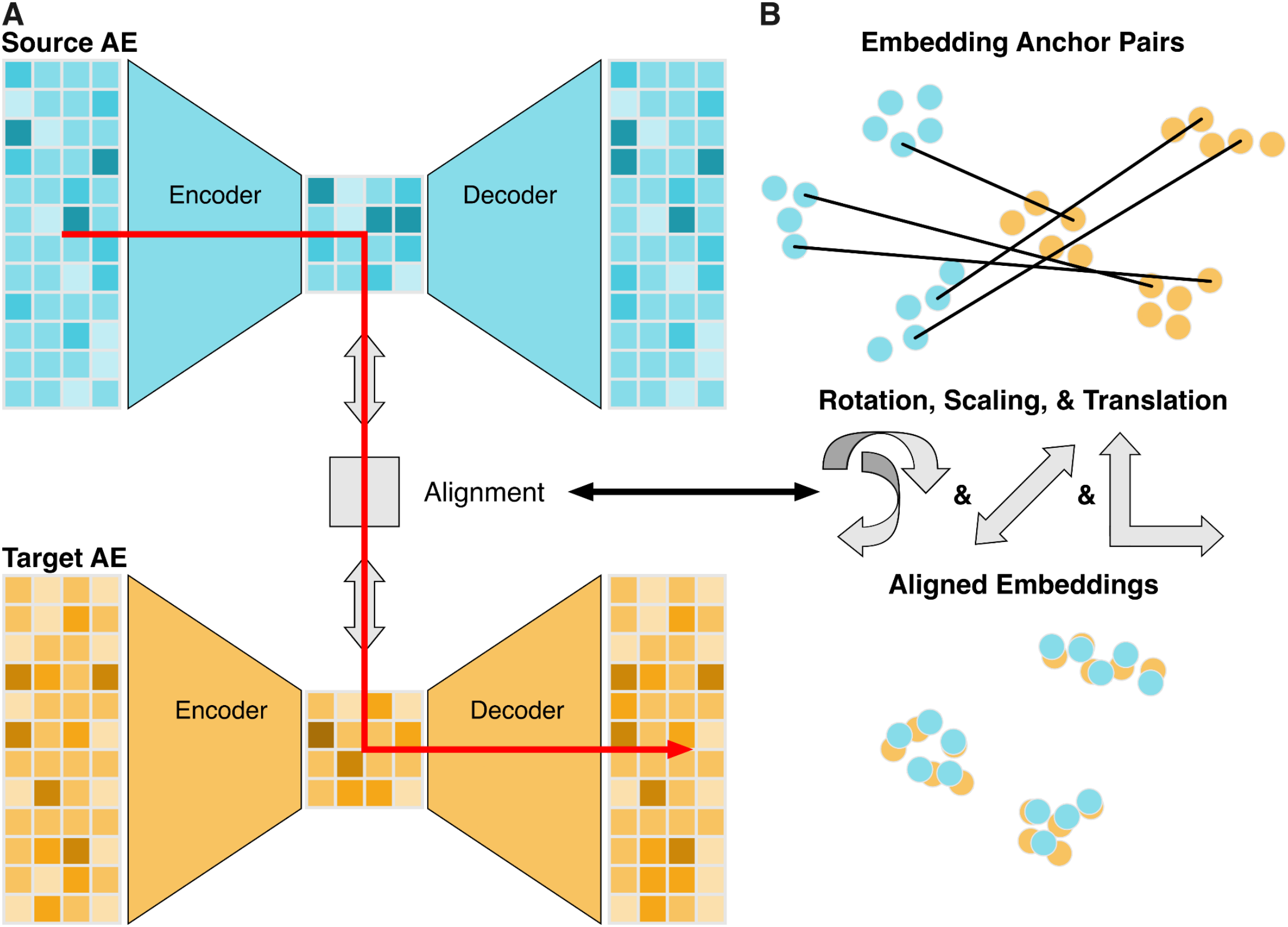
Embedding alignment diagram. **A).**Schematic of an example input-space transform between source (blue) and target (orange) data using associated autoencoders. Source data are encoded, aligned to the target embeddings by orthogonal Procrustes with scaling and translation (grey), and decoded into the target input-space. The red arrow traces the entire transform process. **B)**Alignment of source and target embeddings from (A). Anchor pairs between source (blue) and target (orange) embeddings, shown as connecting lines (top), determine the rotation, scaling, and translation (middle) that map the source onto the target embeddings (bottom).

A framework for embedding space alignment based on a rotational transform limits the degrees of freedom, reducing the dimensionality of the problem space and lowering the requirements for training data. While it isn’t sophisticated enough to model complex non-linear relationships, such as mapping mutational data into an image^7^, it reduces the total number of samples required to provide an optimal alignment. Our testing has demonstrated that, for the datasets included in our benchmarks, as few as 200 anchor points are needed for alignment, while a fully connected feedforward neural network (FFNN), in some tested cases, would need more than the 4,904 paired samples tested to approach an equivalently suitable transformation. The other primary advantage of a linear framework is the extreme reduction of time and memory complexity in obtaining a solution. The Procrustes method^8^ used for the rotational solutions in this study has a closed-form solution, making it more computationally efficient than training a FFNN, and thus practical to embed within a larger algorithmic framework. Other domains have already developed unsupervised alignment algorithms with this technique at their core^5,9^.

A central concern with any translation pipeline is the fidelity of the projected data. Signal loss and the introduction of noise are inevitable, especially when translating between modalities with fundamentally different measurement properties (e.g., inferring protein phosphorylation status from RNA-seq counts). Classical measures such as root-mean-square deviation (RMSD) quantify the absolute drift of numerical values after transformation, yet interpreting the biological significance of a given RMSD value is non-trivial; there is no universally accepted threshold beyond which a translation is deemed unusable. To address this limitation, we propose to evaluate translation quality not only by numerical similarity, but also by the conservation of predictive patterns. Specifically, we will assess whether machine-learning models trained to predict clinically relevant labels (e.g., basal vs. luminal breast cancer subtypes) retain their discriminative power after translation.

With this framework in place, we can assess the feasibility of cross modality transformation. Different types of biological assays represent distinct aspects of a system, but are also heavily correlated. For example, RNA expression is correlated with protein abundance; it can inform probable protein quantities but lacks much of the information about protein lifetime and phosphorylation states. By exploring embedding spaces trained across multiple data modalities, namely methylation, expression, and protein data from The Cancer Genome Atlas (TCGA)^10,11^, we can explore the extent to which information can be inferred using simple linear transforms between embedding spaces.

## Results

### Alignment and benchmarking

To evaluate the feasibility of aligning embedding spaces across heterogeneous biological datasets, we systematically compared several embedding approaches, including recent foundation models and AEs. For benchmarking, we leveraged the TCGA repository together with breast-cancer cohorts from the Metabric study^12^. The TCGA collection offers a distinct advantage: many of its samples have been assayed across multiple modalities, including whole-exome sequencing, whole-transcriptome sequencing, DNA methylation profiling, and Reverse Phase Protein Array (RPPA)^13^. This multimodal data availability, coordinated for a common set of patients, permits a multi-view assessment of embedding consistency. Furthermore, the recently published catalog of molecular pathology for TCGA provides a set of functional assays that can serve as external performance metrics for the rotation-based alignment techniques we tested. Metabric was chosen in addition to TCGA because the molecular subtyping within that cohort is defined by the same PAM50 signature^14^; this ensures a common, well-validated ground truth for molecular subtypes across both datasets. By exploiting these shared subtype labels, we were able to directly compare the fidelity of the embedding alignments produced by each method.

### Overview of alignment methods

The alignment between two embedding spaces requires a transformation model that can be derived using a range of techniques, from simple linear mappings to fully parameterized neural networks. In practice, however, the more complex the model, the larger the training set that is required to achieve reliable optimization. Each additional parameter increases the capacity of the model to fit noise, thereby demanding more data to guard against overfitting. Prior work in natural-language translation has shown that rotational transformations, or orthonormal mappings which preserve distances and angles, are often sufficient to align vector spaces^4^. Consequently, we deliberately constrained our search space to proper orthogonal rotation matrices, thereby drastically reducing the number of free parameters and, with it, the quantity of labeled data needed for training. This reduced-parameter regime is reflected in the range of training set sizes reported in the experiment list below.

Framing the alignment problem as a rotational adjustment is equivalent to finding a rotation matrix between two data sets embedded in Euclidean space. A closed-form solution for this task is provided by the Procrustes method, which has been employed for decades to align three-dimensional protein structures^15,16^. Because the optimal rotation matrix can be computed analytically, the remaining challenge lies in selecting an appropriate anchor set. The quality of the resulting alignment hinges on how well these anchors capture the underlying correspondence between the two embedding spaces.

Because these latent spaces are learned independently, their scales typically differ, and a scaling factor is required to align embeddings. This scalar is conventionally calculated by minimizing the squared distance between source and target anchor pairs. However, when anchor correspondence is noisy, this objective biases the scalar downward, pulling source embeddings toward the target centroid and compressing the source distribution relative to the target^17^. For biologically derived embeddings, where alignment is expected to be imperfect, we similarly determine the optimal rotation via orthogonal Procrustes, then, instead, scale to match the overall spread of the target anchors. This spread matched scalar, at the expected cost of pointwise error, better preserves the scale of the target space by construction and, with it, predictive structure than the conventional least-squares scalar (see Methods; Intra-cohort transformation).

Finally, the source embeddings are translated such that the source and target anchor centroids coincide, allowing the target decoder to be applied to source embeddings for reconstruction. Although formally a similarity transform^18^, we refer to it as a linear transformation, as its non-trivial component, rotation with scaling, is a linear transformation. Translation is fixed by the anchor centroids, serving only as a change of origin that leaves the embedding geometry entirely unchanged.

Anchor pairs in our experiments are either supervised or semi-supervised. In supervised alignment, the exact pairing is known: each sample in the TCGA cohort was profiled using multiple data modalities which can be paired using their primary sample label. Semi-supervised alignment is still guided by external labeling; however, in this case, there is no exact one-to-one mapping of assays that came from the sample. Rather, we can identify the closest related sample using correlation: applying rank-based correlation of gene expression values provides a distance metric between samples to inform the pair selection algorithm (described in materials and methods).

An unsupervised alignment between data sets would involve providing the algorithm with no prior information and requiring it to automatically pair anchors across the sets. There exist unsupervised alignment algorithms that have been demonstrated in the language translation space^19^; however, for the purposes of this analysis, we assume that it is unlikely these methods would provide better results than their supervised and semi-supervised counterparts. This research establishes a baseline of expected performance, serving as a performance benchmark for future unsupervised methods aimed at aligning disconnected datasets. Performance and benchmarking of unsupervised alignments will be left as an exercise for future research.

### Functional benchmarking

Because RMSD alone offers no meaningful threshold for “acceptable” drift and thus cannot guide whether the alignment preserves biologically relevant signal, we developed a functional assessment of the transformations. Specifically, we trained supervised machine-learning models on the target dataset to predict tumor molecular subtypes. The preservation of predictive patterns, particularly the ability to distinguish basal from luminal breast-cancer subtypes, provides a concrete, task-driven measure of utility. In this framework, RMSD captures relative numerical drift, while subtype-classification with these trained classifiers reflects the extent to which the transformed embeddings retain the discriminative information necessary for downstream analyses. This dual approach allows us to evaluate whether any signal loss or added noise undermines the usefulness of the data, or whether the embeddings remain sufficiently informative for practical applications.

To benchmark this approach, we use the recent Tumor Molecular Pathology (TMP) dataset, which defines 106 cancer subtypes across 26 tumor types^10^. Each tumor type constitutes an independent learning task: a predictive model is trained on native samples from a particular modality or dataset and then applied to samples that have been translated into the target modality or dataset. Cross-fold evaluation on native samples provides a reference, or baseline, on achievable performance; the performance drop observed on translated samples quantifies the impact of translation error. Additionally, the PAM50 subtypes shared across the TCGA and Metabric breast cancer cohorts allows us to benchmark cross-cohort translation. Here, we develop semi-supervised embedding space alignment for moving TCGA breast cancer samples, profiled using RNA-seq, to an embedding space created by the Metabric cohort^12^ which was profiled using a microarray-based technology.

### Number of required matches for transformation

The required number of mapped elements in alignment points is of importance. While theoretically it is possible to calculate a transformation between two spaces with as few as two pairs of points, utilizing more points will help to avoid overfitting to a local transformational minima. To evaluate varying counts of alignment pairs used to calculate the alignment (along with Kullback-Leibler regularization and intra-cohort transformation), we partitioned the full TCGA gene set into two disjoint, non-overlapping subsets, denoted *GeneSet_A and GeneSet_ B*, such that every gene within the target set must be imputed when transforming between sets. Each subset was fed into an identical AE architecture, producing two latent representations. Because the same biological samples underlie both AEs, we paired the resulting latent vectors using sample identifiers, thereby generating a training set for the alignment task. The results from our best performing latent dimensionality, 512, in Figure 2A, show that alignment with very few paired points, or anchors, (10) creates a transformation with a mediocre Subtype Recognition of 0.381±0.001 (SEM). Subtype Recognition is reported as the unweighted mean balanced accuracy across cancer types, itself averaged across seeds and splits, and assessed with the aforementioned classifiers. The corresponding mean Transform Error, the mean RMSD between the input-space transformed data and the target data, was 0.119±0.000. For reference, chance-level Subtype Recognition from a uniform DummyClassifier was 0.279±0.003. As the total number of anchors increases, the performance of the transformation improves, appearing to reach a steady point near approximately 200 elements. However, we utilize 400 in subsequent experiments to ensure a margin beyond convergence. Given an alignment where all possible points have been mapped, an optimal Transform Error is 0.053±0.000 with cross-fold Subtype Recognition 0.706±0.001, compared to the Transform Error 0.054±0.000 and Subtype Recognition 0.704±0.001 at 400 anchors, which remained significantly below the Native Baseline Subtype Recognition (Subtype Recognition on held-out, untransformed samples) of 0.736±0.001 (−0.032±0.001 SEM, paired t-test, p=6.93e-7). We see a similar plateau in our other experiments (Figure 3A, 3B), and continue to use 400 anchors, though we do not expect this specific anchor count to hold as a universal optimum.

**Figure 2:**
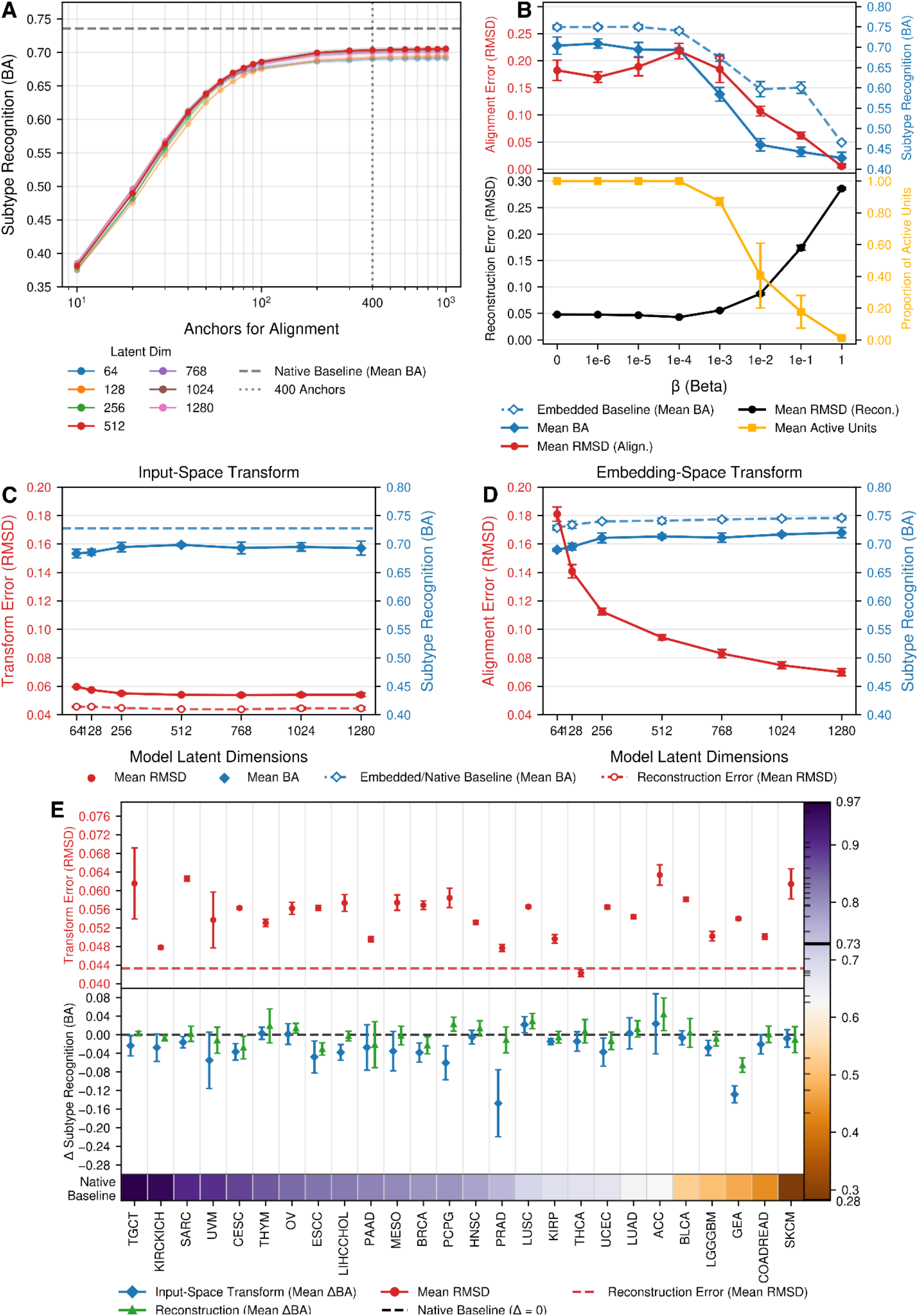
Intra-cohort transformation. Transforms map TCGA RNA GeneSet_A to GeneSet_B (disjoint genes from shared samples). **A)**Input-space gene split transform anchor alignment learning curves. Subtype Recognition (mean balanced accuracy, mean BA) as a function of anchors used for alignment (log-scaled), plotted separately for each autoencoder (AE) latent dimension (color-coded, see legend). Shaded bands represent SEM across n=5 gene split seeds. The horizontal dashed line represents the target set’s (GeneSet_B) Native Baseline Subtype Recognition across seeds while the vertical dotted line at 400 represents the selected anchor count. **B)**Variational autoencoder β (Beta) sweep at 512 latent dimensions and 400 anchors. Top: Alignment Error (red circles, left axis), embedding-space transform Subtype Recognition (solid blue diamonds, right axis), and Embedded Baseline Subtype Recognition (open blue diamonds/dashed line) as a function of β (Kullback-Leibler or KL weight; evenly spaced, 0 and 1e-6 to 1). Bottom: Reconstruction Error (black circles, left axis) and mean proportion of active units (gold squares, right axis). Error bars represent SD across n=5 independent gene split seeds (independently trained AEs). **C&D)** Gene split Subtype Recognition and error by AE latent dimension with 400 anchors. Error bars represent SD across n=5 independent gene split seeds (independently trained AEs). **C)** Input-space transform Transform Error (red circles, left axis), Reconstruction Error (red dashed, open circles, left axis), Subtype Recognition (blue diamonds, right axis), and Native Baseline Subtype Recognition (blue dashed, right axis) across AE latent dimensions. **D)** Corresponding embedding-space transform with Alignment Error (red circles, left axis) in place of Transform Error and per-dimension Embedded Baseline Subtype Recognition (blue dashed, open diamonds, right axis) in place of Native Baseline. No Reconstruction Error is shown. **E)** Gene split performance by cancer type with 400 anchors and 512-dimensional AEs. Top: per-cancer Transform Error (red circles) with Reconstruction Error reference (GeneSet_B encoded and decoded; red dashed). Middle: input-space transform Δ Subtype Recognition (transform minus Native Baseline, blue diamonds) and reconstruction Δ Subtype Recognition (reconstruction minus Native Baseline, green triangles) per cancer, with Δ=0 marked (black dashed). Bottom: heatmap strip of per-cancer Native Baseline Subtype Recognition, ordered by descending Native Baseline. The adjoining colorbar spans the Baseline range, with ticks marking each cancer’s Native Baseline and thick labeled lines marking the panel minimum, mean, and maximum. Error bars represent SD across n=5 independent gene split seeds (independently trained AEs).

**Figure 3:**
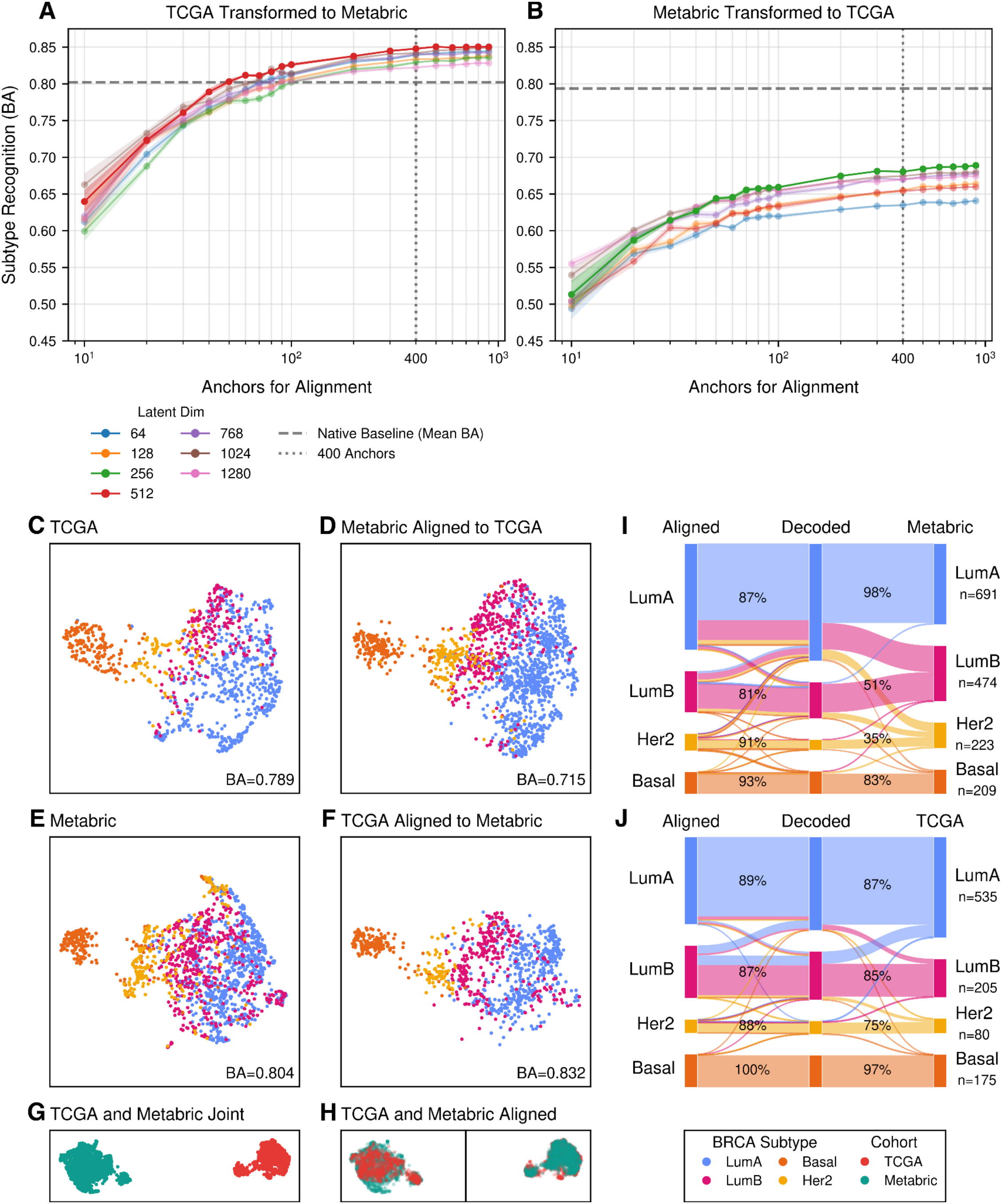
Cross-platform projection. Subtype Recognition and subtype predictions reported in panels C-J are generated by a single classifier per-cohort and representation (embedding or input-space), fit with a single shared anchor set, and are not directly comparable to panels A and B. **A&B)** Input-space cross-cohort transform anchor alignment learning curves. Subtype Recognition (mean balanced accuracy, mean BA) as a function of anchors used for alignment (log-scaled), plotted separately for each Autoencoder (AE) latent dimension (color-coded, see legend). Shaded bands represent SEM across n=5 seeds. The horizontal dashed line represents the target cohort’s Native Baseline Subtype Recognition across seeds while the vertical dotted line at 400 represents the selected anchor count. **A)** TCGA BRCA (Breast Cancer subset) transformed to Metabric. **B)** Metabric transformed to TCGA BRCA. **C-F)** Embedded cohort UMAP projections colored by BRCA subtype with Subtype Recognition. Shared BRCA-subtype/cohort legend at bottom right. **C)** TCGA BRCA data in 256-dimensional embedding space, colored by true subtype, with Embedded Baseline Subtype Recognition. **D)** Metabric aligned to TCGA BRCA (embedding-space transform, 256-dimensional) in TCGA BRCA UMAP space (C), colored by predicted subtype, with Subtype Recognition. **E)** Metabric data in 512-dimensional embedding space, colored by true subtype, with Embedded Baseline Subtype Recognition. **F)** TCGA BRCA aligned to Metabric (embedding-space transform, 512-dimensional) in Metabric UMAP space (E), colored by predicted subtype, with Subtype Recognition. **G&H)** Joint UMAP projections in 1024-dimensional embedding space colored by cohort. **G)** TCGA BRCA and Metabric data embedded in joint UMAP space. **H)** Each cohort aligned to one another (embedding-space transform, 1024-dimensional) and overlaid on the true target cohort in joint UMAP space: TCGA BRCA aligned to Metabric (left) and Metabric aligned to TCGA BRCA (right). **I&J)** Sankey diagrams tracing BRCA subtype classification throughout transform, compared to ground-truth. Aligned: Source cohort embedded and aligned to target cohort (embedding-space transform). Decoded: aligned embeddings decoded through the target decoder (input-space transform). TCGA/Metabric (final stage): Source cohort’s ground-truth subtype. Node height is proportional to the sample count at a given stage, links colored by each sample’s true subtype. Percentages annotate recall between source and destination nodes. **I)** Metabric to TCGA BRCA with 256-dimensional AE. **J)** TCGA BRCA to Metabric with 512-dimensional AE.

The total number of anchor points required to produce a usable alignment can be below the total number of dimensions. With fewer anchors than latent dimensions, the cross-covariance matrix used to calculate the rotation matrix is rank-deficient, and singular value decomposition (SVD) does not contain enough information to completely constrain the alignment. The singular values for the unconstrained subspace are zero in principle, but, depending on the implementation of SVD, are typically returned as values indistinguishable from zero due to numerical imprecision, leaving the corresponding singular vectors not uniquely determined. In essence, the directions spanned by the anchors, capturing the dominant principal components conveying important information, are aligned, but the rotation in the remaining directions may be arbitrary. We account for the possibility of different rotations in the unconstrained subspace leading to different results by running with different random seeds, and incorporating the results into our error bars.

### The effects of KL regularization on recognition

In modeling Variational Autoencoders (VAEs)^20^, Kullback-Leibler (KL) divergence is used as a regularization term to encourage the embedding space to follow a prior, typically standard normal, distribution. The value β is used as a coefficient to scale this term in the loss function^21^; at β = 0, KL no longer contributes, pressure towards normality is removed, and the model is effectively reduced to a standard Autoencoder. To assess KL regularization we utilize the cross-TCGA RNA datasets, or *GeneSet_A* and *GeneSet_B* pairings. Sweeping β (Figure 2B), Reconstruction Error (mean RMSD between target data and target data encoded and decoded back into target input space) and the proportion of active units^22^ (latent dimensions that still encode sample variation; see Methods) remained stable until β reached 1e-4 (0.043±0.000 SD, 100% units active). Beyond this threshold, both metrics worsened as β increased in magnitude, incurring Reconstruction Error 0.286± 0.002 and 1.2% of units active (0.012±0.003) at β=1. In this experiment, Subtype Recognition is assessed using the non-decoded aligned embeddings, isolating transform performance from any decoder introduced error. This embedding-space transform effectively consists of embedding and alignment alone. We train subtype classifiers on *GeneSet_B* embeddings and apply them to *GeneSet_A* embeddings aligned to *GeneSet_B*, rather than decoding aligned data back into input space for assessment, as in the full input-space transform. The resulting embedding-space Subtype Recognition followed a similar pattern to the Reconstruction Error and active units (Figure 2B), stable to β=1e-4 (0.693±0.005), then falling to 0.427±0.014 at β=1. Alignment Error, the embedding-space equivalent of Transform Error, was the only metric that did not consistently worsen as β increased (Figure 2B). It worsened as β increased from 0 to 1e-4 (0.182±0.019 to 0.218±0.014), then improved with increasing β, achieving error=0.005±0.002 at β=1. This improvement likely reflects posterior collapse^23,24^ rather than a genuine improvement in alignment performance. As posterior collapse occurs, embeddings converge to the prior distribution and carry little information, making alignment trivial and other tasks, such as reconstruction and classification, challenging. Based on these results, β was set to 0, producing standard AEs for all experiments.

### Intra-cohort transformation

In our initial study, we focused on intra-cohort transformations implemented with a supervised learning framework. The goal was to evaluate whether a learned mapping between two embedding spaces, each derived from the same RNA-seq modality, could serve as a proxy for feature-level imputation. To this end, we used the *GeneSet_A* and *GeneSet_B* partitions and paired embeddings described above. Figure 2 panel C reports the Transform Error incurred when transforming embeddings from *GeneSet_A* into the input-space of *GeneSet_ B*, together with the corresponding Subtype Recognition. In an effort to quantify the degree of information loss attributable to complete gene imputation, we swept proportions of gene-set overlap, and found that imputation is surprisingly robust. Because Subtype Recognition depends jointly on all genes and cannot be attributed to imputed or shared genes individually, we assessed imputation by comparing Transform Error between these gene groups. Genes unique to the target gene set (*GeneSet_B)* and associated AE are reconstructed nearly as accurately as genes both AEs were directly trained on. Though imputed genes were reconstructed with significantly higher Transform Error than genes shared between the two sets and associated AEs (paired t-test, Bonferroni-Holm corrected, p<0.001 at all levels), this effect was practically negligible. Imputed gene Transform Error exceeded shared Transform Error by only 0.0004-0.0006 (∼0.8-1.2% relative increase) across all overlap levels tested. Imputing genes entirely absent from the source set therefore costs little relative to transforming genes present in both the source and target sets.

With the cost of imputation established as negligible, we returned to the disjoint sets to identify the optimal AE latent dimensionality and locate where performance is lost across the rotation-based transform pipeline. Sweeping latent dimensionality, we found that the 512 latent dimension embedding space and AEs (TCGA-SETA/SETB-RNA-AE-512) produce the optimal Subtype Recognition 0.699±0.003 (SD) relative to the Native Baseline Subtype Recognition 0.728±0.007, though this performance is relatively consistent beyond 128 latent dimensions (Figure 2C). At this dimensionality, we also compared scaling approaches, in which the spread-matched scalar yielded higher Subtype Recognition than the conventional least-squares scalar (+0.0030.001 SEM, p=0.014) with no significant difference in Transform Error (-0.00010.0001 SEM, p=0.116). Interestingly, performance is matched or improved at every tested latent dimensionality using the embedding-space transform, bypassing the decoder and conducting inference in embedding space (pooled Δ Subtype Recognition=0.016±0.002 SEM, p=1.14e-3; per-dimension tests below; Figure 2C, Figure 2D). At 512 dimensions, the embedding-space transform approach yields 0.713±0.004 (SD) Subtype Recognition compared to the Embedded Baseline (Subtype Recognition on held-out, unaligned target embeddings) performance of 0.741±0.005 (at 512 latent dimensions), an improvement over input-space transform performance.

When comparing Alignment Error to Transform Error, we see that, at low AE dimensionality, Alignment Error is poor (0.181±0.005 SD at 64 dimensions vs ≤0.094±0.002 at 512 dimensions and above) compared to Transform Error. This suggests that the decoder is correcting for suboptimal alignment at the level of individual samples (Figure 2C, Figure 2D). However, this correction does not carry over to Subtype Recognition, as embedding-space Subtype Recognition meets or exceeds that of the input-space transform at every dimensionality (Δ Subtype Recognition +0.007 at 64 to +0.027 at 1280 dimensions; p<0.05 at 128 and 512–1280, paired t-test, Bonferroni-Holm corrected). As the gap between Alignment and Transform Error shrinks, this embedding-space Subtype Recognition advantage generally grows. This suggests that the decoder, in reconstructing into target input space, induces some amount of additional uncertainty correcting pointwise error, and that working in embedding space can provide better Subtype Recognition for model transfer. Encoding and decoding, or reconstruction of held-out target data, serves as an approximation of the loss in subtype classification attributable to the autoencoder, allowing transform-specific loss to be roughly isolated by comparison. This loss in Subtype Recognition incurred through reconstruction is significantly less than the loss incurred from the input-space transform (paired t-test on seed-level means, p=3.07e-6, Bonferroni-Holm corrected), though both effects are modest in magnitude (Transform -0.029±0.003 SEM, Reconstruction -0.002±0.003, or 4.0% and 0.3% of the Native Baseline). Further, input-space transform Subtype Recognition loss is significantly greater than 0 (one-sample t-test, p=3.80e-4, Bonferroni-Holm corrected), but its magnitude remains small, indicating that the transform contributes a small amount of information loss beyond reconstruction alone (Figure 2E).

### Platform transformations

Independently seeded encoding models may organize their embedding spaces differently, which raises the question of whether this alignment is robust to random initialization. Procrustes-aligned embeddings from independently seeded TCGA breast cancer subset (BRCA) RNA-seq AEs largely preserved Subtype Recognition performance from the reference AE, TCGA-BRCA-RNA-AE-512-42. The mean embedding-space transform Subtype Recognition across 4 seeded AEs (0.818±0.038 SD) did not differ significantly from the reference seed 42’s baseline Subtype Recognition (0.826±0.040, 95% CI [-0.019, 0.004], one sample t-test on per-seed differences p=0.122, n=4 seeds), with a mean difference of -0.008±0.004 (SEM), assessed using 5 independently trained classifiers. Having established that this alignment is capable of effectively reorganizing latent space without significant information loss, we address whether this approach generalizes across distinct platforms. Transformations necessitated by platform effects pose a broader problem than those from random initialization, as they are introduced through systematic differences between technologies rather than stochastic variation.

In transcriptomic research, batch-correction algorithms are routinely employed to mitigate technical artifacts arising from disparate datasets of the same assay type, yet they can also be applied to harmonize data generated on different platforms. The most informative test of such an approach is a direct comparison of two distinct technologies that assay the same biological quantity, for instance, juxtaposing RNA sequencing-derived transcriptional abundances with microarray-derived probe intensities. However, these methods are generally limited to correcting shared features across datasets, whereas this alignment projects samples into a common embedding space, additionally imputing features entirely absent from the source platform. To evaluate this approach, we aligned the Metabric cohort with samples drawn from the TCGA BRCA subset, a transformation that is both cross-platform and cross-cohort. Although the two collections were assembled at different time periods and processed with separate technologies, both datasets include expression measurements that have been used to compute the PAM50 score, which provides a common reference for subtype classification and thus a useful ground truth for transfer learning.

Because the two cohorts share no patients, a fully supervised alignment is infeasible, and we resorted to a semi-supervised strategy. This approach first identified pairs of samples that exhibited the strongest concordance in gene-level expression, using Spearman’s rank correlation to accommodate the disparate scaling of RNA-seq transcripts per million (TPM) values versus microarray intensity measurements. The resulting matched pairs were then leveraged to learn a transformation that aligns the two embedding spaces while preserving subtype-specific signals.

We benchmarked the rotation-based alignment against two established cross-platform methods. The first, implemented in a prior tumor molecular pathology publication^10^, applies linear normalization based on matching 10/90 quantiles. Implementing this approach yielded a Subtype Recognition of 0.859 from TCGA BRCA to Metabric and 0.654 from Metabric to TCGA BRCA. Our rotation-based approach (input-space transform) matched TCGA to Metabric performance (0.857±0.009 SD, p=0.379) and outperformed the rescale in the Metabric to TCGA direction (0.688±0.009 SD, p=2.46e-12). It also significantly lowered Transform Error in both directions (0.112±0.000 vs. 0.258, p=1.91e-50, and 0.127±0.000 vs. 0.161, p=1.50e-38, Bonferroni-Holm corrected). The second approach, MBatch EBN+^25^, is an empirical Bayes toolkit widely used for cross-platform batch correction. Using the same 400 anchor pairs, per seed, as pseudo-replicates, rotation outperformed MBatch EBN+ in both directions on both metrics. Subtype Recognition was higher from TCGA BRCA to Metabric (0.858±0.009 vs. 0.852±0.004, p=6.72e-3) and from Metabric to TCGA BRCA (0.688±0.009 vs. 0.619±0.005, p=9.27e-21), while Transform Error was lower in both directions (TCGA BRCA to Metabric: 0.112 ±0.000 vs. 0.146±0.000, p=3.35e-39; Metabric to TCGA BRCA: 0.127±0.000 vs. 0.157±0.000, p=8.78e-37; paired t-tests across seeds, Bonferroni-Holm corrected). Beyond its better performance, the rotation-based approach offers a practical advantage over both methods, which operate only on features shared between platforms. Spearman correlations on genes common to both assays are used to determine anchor correspondence and are not directly utilized by the rotation-based transform operating on the full set of embeddings. Thus, once an alignment is fit, no symbol mapping is needed, and features absent from one platform can be imputed.

Having shown that the rotation-based approach is robust to initialization and matches or outperforms established methods, we next examined its cross-platform performance in each direction between the TCGA BRCA and Metabric cohorts. Utilizing the semi-supervised approach for anchor selection, once again, we see Subtype Recognition performance plateau near 200 anchors. Interestingly, with all AE latent dimensionalities, for the TCGA BRCA to Metabric transform, we see Subtype Recognition match or outperform Native Metabric Subtype Recognition from 100 anchors onward (Figure 3A). At 400 anchors, similarly chosen to maintain a margin beyond stabilizing performance, the rotation-based approach, at 512 latent dimensions (TCGA-BRCA-RNA-AE-512), achieves a Subtype Recognition 0.848±0.002 (SEM), significantly higher than the Native Baseline Metabric performance, 0.802 (p=2.55e-5), Native Baseline TCGA BRCA performance, 0.794 (p=5.03e-6), as well as both cohorts’ Embedded Baselines at 512 dimensions (Metabric 0.781, p=2.91e-6; TCGA BRCA 0.812, p=8.54e-4). In the TCGA BRCA to Metabric direction, bypassing decoding significantly reduces performance relative to the input-space transform (p=9.74e-5). The embedding-space variant falls to a Subtype Recognition of 0.833±0.001, yet still outperforms all four Baselines (Native Metabric p=2.52e-5, Native TCGA BRCA p=2.80e-6, Embedded Metabric p=2.08e-6, Embedded TCGA BRCA p=2.87e-3). This pattern is consistent with Metabric’s Embedded Baseline, 0.781±0.001, underperforming its Native Baseline, 0.802±0.001. Thus, transforming TCGA BRCA into Metabric space, with or without decoding, yields Subtype Recognition beyond that achieved within either cohort, natively or embedded. The Metabric to TCGA BRCA transform, however, does not exhibit this same trend. While we see a similar plateau in performance near 200 anchors, Subtype Recognition at 400 anchors, even for the best-performing AE, at 256 dimensions (META-RNA-AE-256), is substantially worse than Native TCGA BRCA (Figure 3B). At 400 anchors, the input-space transformation attains a Subtype Recognition 0.681±0.001, while the embedding-space transform attains a Subtype Recognition 0.718±0.001, both significantly worse than TCGA BRCA and Metabric Native Baselines (p<1e-6). Here, unlike TCGA BRCA to Metabric, decoding incurs a significant cost, with the embedding-space transform outperforming its input-space counterpart (p=7.25e-6).

To inspect this directional asymmetry, we visualized these alignments using UMAPs^26^, fitting separate projections to each cohort’s unaligned embeddings and mapping each cohort’s aligned embeddings into the opposing cohort’s UMAP space. Both cohorts align well in a joint projection (Figure 3H), though Metabric’s aligned embeddings (Figure 3D) occupy space previously empty in TCGA BRCA (Figure 3C). TCGA BRCA’s aligned embeddings (Figure 3F), on the other hand, occupy space well defined by Metabric (Figure 3E). Tracking predictions through the transform process, from the embedding-space (aligned) to input-space transform (decoded), back to the true subtypes, shows the transform steps and associated misclassified subtypes likely contributing to performance loss. Namely, for Metabric to TCGA BRCA (Figure 3I), we see that Luminal A vs Luminal B (LumA vs LumB) differentiation contributed heavily to performance loss, as can be expected for subtypes from a single continuous luminal group^27,28^. For TCGA BRCA to Metabric, we generally see better subtype concurrence, with 100% of Basal subtype input-space transform predictions also being Basal embedding-space (aligned) predictions (Figure 3J). Cross-platform alignment can therefore exceed Native performance, though its success here depends on direction, consistent with how well each cohort’s aligned samples are represented in the target cohort’s UMAP space.

### Multimodal transformation

There are biological connections between different omic modalities; for example, gene expression values can be correlated with protein abundance, and methylation is associated with reduced gene expression. Because of the complexity of biological processes, these relationships are not always directly predictive. Previous studies have shown that the connection between RNA and protein levels correlate with a coefficient of 0.52^29^. To assess cross-modality transforms broadly, we used 5,211 TCGA samples (with TCGA cancer type labels) profiled by RNA-seq, RPPA, and methylation assays, along with a smaller subset of 4,295 samples also profiled by at least one whole-slide histopathology image. 512-dimensional embeddings for the first three modalities (RNA, RPPA, methylation) were generated using AEs, TCGA-RNA-AE-512, TCGA-RPPA-AE-512, and TCGA-METH-AE-512, respectively. An additional RNA set of embeddings was also generated via the BulkFormer-93M foundation model^30^, with 400 anchors being used for alignment across the board.

As seen later in Figure 5A, certain modalities exhibited large asymmetries in their forward and backward transforms, particularly acute in the case of TCGA RNA and RPPA. Given this asymmetry, we examined the TCGA RNA and RPPA input-space transforms in greater detail with a larger set of 6142 TCGA samples with cancer-type labels that were profiled by both RNA-seq and RPPA. The RPPA panel contains 487 proteins generally selected based on their importance in oncogenic processes and therefore does not represent the average landscape of the human proteome. Because these elements are major factors in oncogenic processes, many downstream elements are likely determined by their status. This information could provide additional context to determining protein levels from gene expression data, even when traditional direct gene connections show very little correlation. Using the TMP labels with RPPA as the input source, we then trained subtype classifiers, applied them to the transformed data, and compared Subtype Recognition to that of the Native RPPA data (cross-fold). Transforming the RNA (TCGA-RNA-AE-512) embeddings with 400 anchors to predict RPPA (TCGA-RPPA-AE-512) values achieved Transform Error 0.096±0.000 SEM, Subtype Recognition 0.477±0.001, and correlation coefficient 0.820±0.000 (Figure 4A, Figure 4B). Compared to the Native RPPA baseline (0.573±0.001), this is a modest loss in Subtype Recognition performance, especially given that RPPA values were entirely inferred from RNA-seq. Surprisingly, for many cancer types, there is little degradation of performance in using transformed data (Figure 4C). Reversing the direction, rotating the RPPA embeddings with 400 anchors to predict TCGA RNA values, yielded worse Subtype Recognition performance, with Transform Error 0.124±0.000, Subtype Recognition 0.445±0.001, and correlation coefficient 0.876±0.000 (Figure 4A, Figure 4B). Here, per-cancer performance degradation is more severe when using transformed data (Figure 4D). This gap is likely understated, given RNA’s higher Native Baseline performance of 0.699± 0.001.

**Figure 4:**
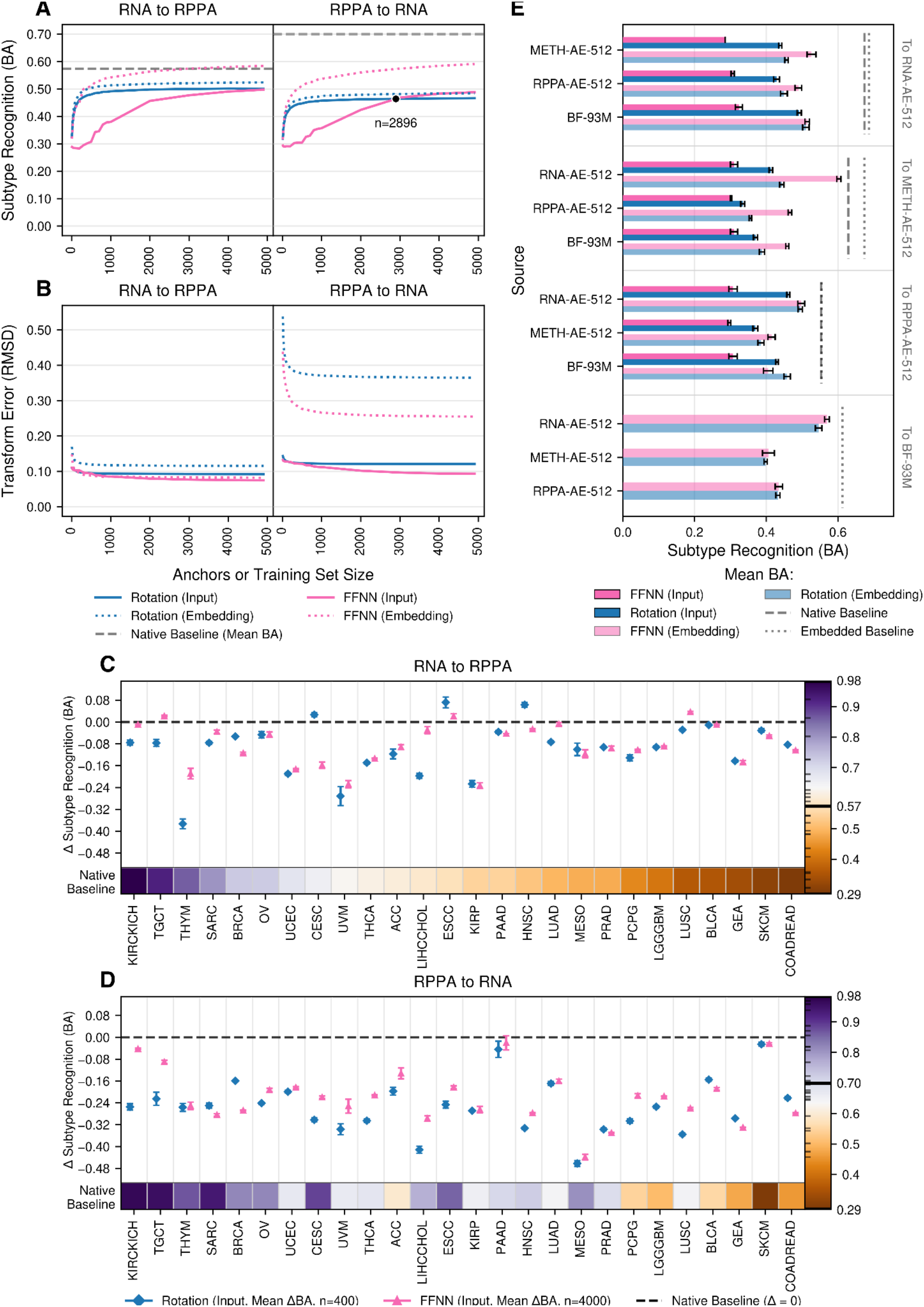
Cross-modality transform FFNN comparison. **A&B).**Rotation vs. feedforward neural network (FFNN) cross-modality learning curves sweeping anchor or training set size for TCGA RNA to TCGA RPPA and TCGA RPPA to TCGA RNA transforms at 512 latent dimensions (TCGA-RNA-AE-512, TCGA-RPPA-AE-512). Rotation input-space transform (blue solid), rotation embedding-space transform (blue dotted), input-space FFNN (pink solid), and embedding-space FFNN (pink dotted). Shaded bands represent SEM across n=5 seeds. **A)** Subtype Recognition (mean balanced accuracy, mean BA), with Native Baseline Subtype Recognition (black dashed) and the input-space rotation and FFNN intersection (black point). **B)** Transform and Alignment Error (mean RMSD) for the input-space (solid) and embedding-space (dotted) transforms, respectively. **C&D)** Cross-modality input-space transform performance by cancer type. Top: input-space mean Δ Subtype Recognition (transformed minus Native Baseline) per cancer for rotation with 400 anchors and 512-dimensional AEs (blue diamonds) and the input-space FFNN trained on 4000 paired samples (pink triangles), with Δ=0 marked (black dashed). Bottom: heatmap strip of per-cancer Native Baseline Subtype Recognition, with cancers in both panels ordered by descending Native Baseline in C. The adjoining colorbar spans the Native Baseline range shared across C and D, with ticks marking each cancer’s Native Baseline and thick labeled lines marking the shared minimum and maximum and the panel mean. Error bars represent SD across n=5 seeds. **C**) TCGA RNA to TCGA RPPA (TCGA-RNA-AE-512 to TCGA-RPPA-AE-512). **D**) TCGA RPPA to TCGA RNA (TCGA-RPPA-AE-512 to TCGA-RNA-AE-512). **E)** Cross-modality Subtype Recognition across TCGA RNA (TCGA-RNA-AE-512), methylation (TCGA-METH-AE-512), RPPA (TCGA-RPPA-AE-512), and BulkFormer-93M (12 directed pairs), grouped by target modality. Transforms are evaluated in embedding space (solid bars; mapped 512-dimensional source-to-target embeddings scored against target modality embeddings) and input space (faded bars; scored against measured target features). FFNNs (pink) map between embeddings (embedding-space FFNN) or directly between measured features without an autoencoder (input-space FFNN), while rotation (blue) aligns embeddings, decoding via the target’s decoder for input-space evaluation; all are fit on the same 400 anchors. Pairs targeting BulkFormer-93M show embedding space only, given the lack of decoder. Target Embedded (black dashed) and Native (black dotted) Baselines are indicated. Error bars represent SD across n=5 seeds.

**Figure 5:**
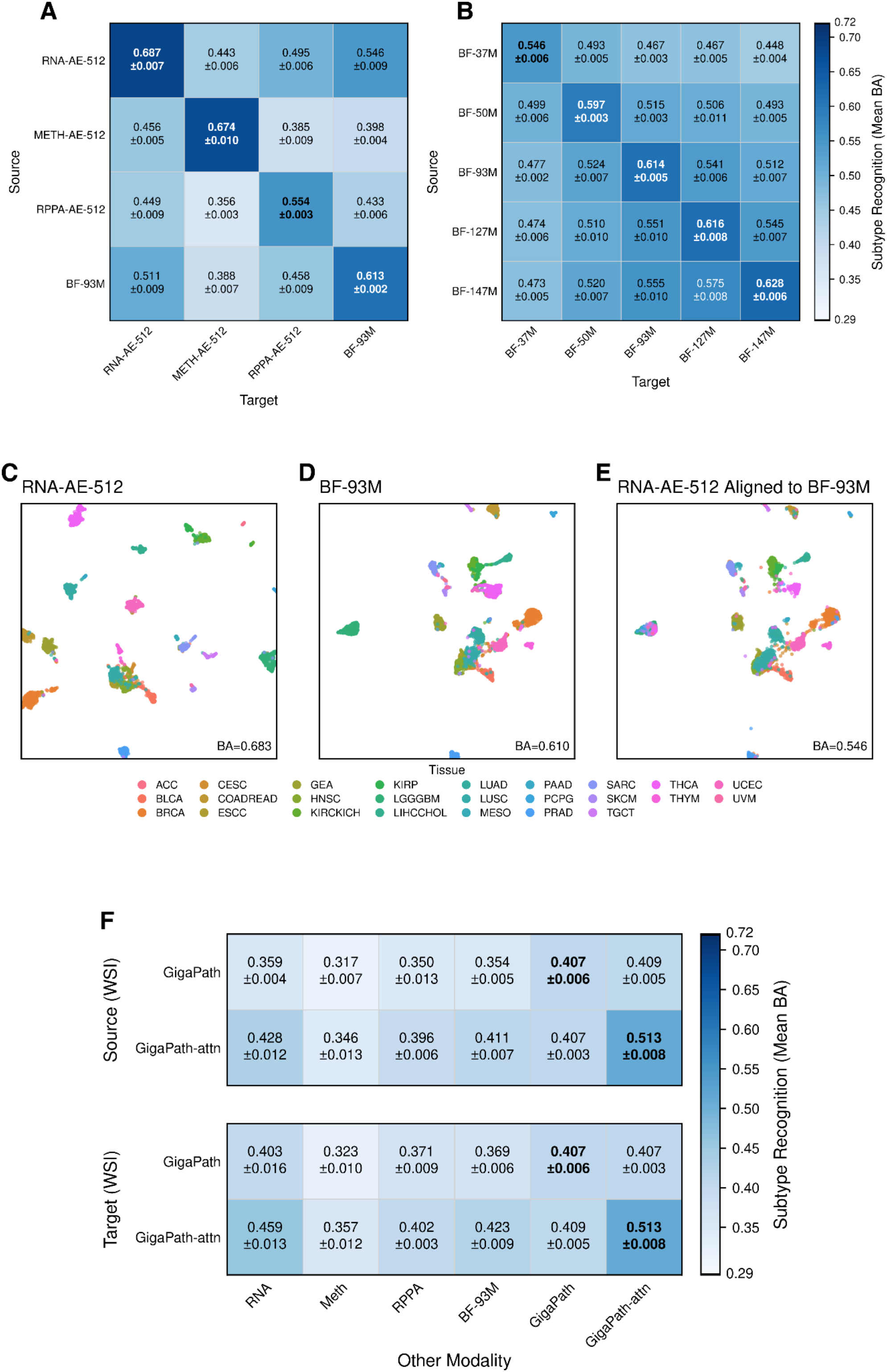
Cross-Model and Cross-Modality Transforms. **A&B)** Cross-modality Subtype Recognition (BA) matrices at 512 latent/embedding dimensions, rows = source, columns = target, diagonal (bold) = Native Baseline Subtype Recognition. Procrustes rotation-based approach at 400 anchors. Values are mean ± SD across n=5 seeds. Color scale shared across A and B (0.29–0.72 BA), darker = higher Subtype Recognition. A) RNA, methylation, RPPA, and BulkFormer-93M (4×4). B) BulkFormer-37M, -50M, -93M, -127M, and -147M (5×5). **C-E)** UMAP of native source, native target, and source rotated into target space (Procrustes, 400 anchors), to assess whether rotation approach preserves embedding structure. TCGA-RNA-AE-512 and BulkFormer-93M (both natively 512-dim, no zero-padding); rotation fit on 400 randomly sampled anchors (seed 42), with only the held-out (non-anchor) points shown. Points colored by TCGA tissue type (25 groups, shared legend). Subtype Recognition (across n=5 seeds) from the main cross-modality analysis. C) TCGA-RNA-AE-512 (native). D) BulkFormer-93M (native). E) TCGA-RNA-AE-512 Aligned to BulkFormer-93M. **D)** GigaPath/GigaPath-attn cross-modality Subtype Recognition motif: transfer Subtype Recognition in and out of the two WSI embeddings, at 512 latent/embedding dimensions (BulkFormer-93M fixed 512; GigaPath/GigaPath-attn fixed 768, native omics zero-padded to match), diagonal (bold) = Native Baseline Subtype Recognition. Procrustes rotation approach at 400 anchors. Values are mean ± SD across n=5 seeds. Top strip: rotated out of the WSI embedding (GigaPath/GigaPath-attn as source). Bottom strip: rotated into the WSI embedding (GigaPath/GigaPath-attn as target).

We compared the performance of the rotation-based transform to that of two FFNNs. The first, trained to predict target-modality features directly from source-modality features without AEs, replaced the entire encode-align-decode pipeline of the input-space transform and was assessed in input space. The second FFNN replaced only the alignment step, mapping source embeddings onto target embeddings and was assessed in embedding space, comparing the FFNN against the alignment step of rotation-based transform alone. We refer to these as the input-space and embedding-space FFNNs, respectively, paralleling the input-space and embedding-space transforms. Both FFNNs were trained on identical anchor sets used to fit the rotation-based alignment, ensuring like-for-like comparisons in both directions between TCGA RPPA protein and RNA-seq expression levels. The input-space FFNN serves as a simplified representative of neural networks commonly employed for cross-modality prediction^31–33^ and is a natural comparator, because its non-linear capacity allows it to approximate the full non-linear encode-align-decode mapping of the rotation-based approach. These FFNNs were trained using sets of up to 4904 samples (the full per-cancer stratified 80% training pool) without converging, whereas the rotation was constructed from 400 anchor points, with AEs trained on each modality independently, requiring no paired samples. The input-space rotation-based transform outperformed the input-space FFNN in Subtype Recognition at all tested training set sizes for RNA to RPPA, and up to approximately 2900 samples for RPPA to RNA, beyond which the input-space FFNN performed better (Figure 4A). In contrast, the input-space and embedding-space FFNNs achieved lower Transform and Alignment Error, respectively, than the rotation-based approach across nearly all sample sizes, with the exception of Transform Error over a few small intervals (RNA to RPPA: 10-20 and 90-300; RPPA to RNA: 200; Figure 4B).

The comparison to FFNN transforms was further extended to other cross-modal TCGA translations, evaluated in embedding and input space using the same 400 anchor sets. In the embedding-space rotation-based transform vs embedding-space FFNN comparison, the FFNN and rotation are very close, with a slight edge in average Subtype Recognition of 0.039±0.0011 towards the FFNN. This parity does not survive in the raw feature space, where input FFNN performance dramatically falls. On average, the input-space rotation-based transform exceeds the input-space FFNN Subtype Recognition by 0.110±0.0073, with the FFNN effectively just reproducing results akin to the unaligned baseline.

While FFNNs offer functional mapping across complex modalities, the rotation-based approach reveals fundamental geometric relationships between latent spaces without requiring extensive parameter training. To better understand these intrinsic spatial alignments, we systematically evaluated Baseline and rotated Subtype Recognition across each modality using the rotation alignment alone. The Embedded Baseline, in-modality Subtype Recognition performance was highest for TCGA RNA (0.687±0.007), followed by TCGA methylation (0.674±0.010) and TCGA RPPA (0.554±0.003). The TCGA RNA embeddings generated by BulkFormer-93M achieved an Embedded Baseline Subtype Recognition of 0.613±0.002. Cross-modal embedding transform Δ Subtype Recognition ranged from -0.318±0.010 (RPPA rotated into the methylation space) to -0.066±0.011 (for TCGA RNA rotated into the BulkFormer-93M space), relative to the target’s Embedded Baseline (Figure 4E/5A). Rotation improved Subtype Recognition over the untransformed source Embedded Baseline, but this improvement is variable. TCGA RNA rotated into the BulkFormer-93M space approaches the Embedded Baseline Subtype Recognition of BulkFormer-93M, a reasonable outcome given the two embeddings share the same RNA inputs. Interestingly, this does not appear to be the case with the reverse process of BulkFormer-93M rotated into the TCGA RNA space, where the gap between rotated and Embedded Baseline Subtype Recognition is substantial. This suggests that while BulkFormer-93M preserves the geometric structure of the original RNA space, its higher-capacity representations (owing to a complex foundation model) capture excessive features that cannot be fully projected back into the lower-capacity autoencoder space via a rigid rotational alignment alone. Regardless, TCGA RNA rotated into BulkFormer-93M alignment outperformed all cross-modal rotations.

To visually inspect the clustering distribution of the rotated embeddings, we used the TCGA RNA-to-BulkFormer alignment as an exemplar. Mirroring the cross-cohort visualization (Figure3C-F), we fit separate UMAP projections to the unaligned TCGA RNA and BulkFormer embeddings, then projected the aligned TCGA RNA embeddings into the BulkFormer UMAP space (Figure 5C-E). Visually, the aligned embeddings recapitulate the target BulkFormer clusters without collapsing towards cluster centroids, an artifact of squared-error-optimized mappings. Crucially, preserving this intra-subtype variance ensures the rotated embeddings remain useful for downstream, subtype-specific analyses.

Having previously demonstrated that our linear rotation-based alignment is robust to random initialization, and recognizing that performance gaps in cross-modal alignment might stem from non-linearities in complex model spaces, we next investigated whether latent spaces across different architectural variants of the same foundational model can be aligned using the same approach. To test this hypothesis, we examined cross-model transformations across scaling regimes of pre-trained BulkFormer models applied on the same TCGA dataset. The empirical results, however, show only minor deviations from the shallow-network baseline, suggesting that, at least for this data set, the rotational assumption remains valid. As shown in Figure 5B, alignment between embeddings generated by the 127M (8 layers, 8 attention heads and 640 embedding dimensions) and 147M (12 layers, 8 attention heads and 640 embedding dimensions) versions of the BulkFormer foundation model on the same TCGA data demonstrated a bidirectional average Subtype Recognition of 0.557±0.008. This represents a notable improvement over the no-rotation control of 0.286± 0.011 and approaches the Embedded Baseline Subtype Recognition of 0.617±0.008. These results indicate that, even with more complex models, embeddings of the identical data from model variants of different depth can be aligned with little information loss, provided dimensionality matches.

This experiment was then extended to assess the impact of various embedding sizes using the 37M (1 layer, 8 heads, 128 embedding dimensions), 50M (2 layers, 8 heads, 256 embedding dimensions), and 93M (6 layers, 8 heads, 512 embedding dimensions) BulkFormer models, alongside the aforementioned 127M and 147M versions. To align these dissimilar sizes, we applied zero-padding to the smaller embeddings. Rotated Subtype Recognition varied between 0.447±0.004 when rotating 37M embeddings into the 147M space (compared to an Embedded Baseline of 0.623±0.005 and non-rotation Subtype Recognition of 0.286±0.002), up to a Subtype Recognition of 0.568±0.007 when rotating 147M embeddings into the 127M embedding space (compared to an Embedded Baseline 0.611±0.006 and non-rotation Subtype Recognition of 0.284±0.007). Consistently, rotational alignment improved Subtype Recognition over the no-rotation Baseline of 0.284±004, with higher transfer Subtype Recognition observed between adjacent embedding sizes. Although the standard zero-padding provides a functional benchmark for dimension compatibility, further refining semantic alignment between non-adjacent embedding sizes presents a notable avenue to further enhance downstream task performance.

While these results demonstrate that a linear rotation-based approach can effectively bridge differing embedding dimensions within molecular foundation models, we next sought to test whether this alignment framework extends to multi-modal representations spanning entirely distinct spatial scales. To evaluate cross-modal translation from molecular profiles to morphological tissue phenotypes, we incorporated whole-slide histopathology images using the Prov-GigaPath foundation model^34^.

We first generated whole-slide embeddings using the Prov-GigaPath foundation model for histopathology. However, reasoning that the training objectives used to produce the final slide level embedding might not emphasize the small regional features most pertinent to our subtyping task, we also extracted the tile-level embeddings from the Prov-GigaPath model. These tile-level features were processed using multiple instance learning (MIL) with multi-head attention^35^ to generate a 768-dimension vector per patient.

As shown in Figure 5F, these learned MIL-derived embeddings demonstrated an improved Embedded Baseline Subtype Recognition of 0.543±0.010 compared to the 0.407±0.005 for the default whole-slide embeddings from Prov-GigaPath itself. Furthermore, the MIL-derived embeddings consistently performed better across all rotation tasks, both when being rotated into the subspaces of other modalities and when serving as the target space for incoming rotations. The overall generally lower Subtype Recognition from these Prov-GigaPath embeddings is likely due to the inherent biological distance between the morphological phenotypes captured in H&E slides and the strict molecular definitions of these cancer sub-types. While modalities like RNA-seq and methylation directly measure the molecular state defining these subtypes (albeit at different stages), histopathology relies on much further downstream structural changes that may not exhibit a perfect one-to-one mapping with molecular heterogeneity.

## Discussion

### Effects of model variational regularization

VAE-based models are regularized using KL divergence, which moves samples into a smooth distribution in latent space. This regularization is highly useful for sample interpolation and synthesis^1^, as space between any two points in a sample cohort is likely to produce a valid signal. Without this regularization, samples may be positioned to create a space that is more sparse, in which empty areas, when reconstructed into complete input-space representations, produce noise. Our results demonstrate that this regularization makes alignment between embeddings more difficult (prior to posterior collapse) and impairs subtype classification (Figure 2B). This is consistent with prior work establishing that increasing β coerces the encoder distribution to more closely match the prior, constraining the latent bottleneck’s effective capacity^36^. In practice, this translates to compression. Clusters separated by sparse expanses in unregularized AEs are pressed together, narrowing the margins between them. Consequently, alignment and subtype classification become markedly more difficult. This behavior supports the view that regularization is a crucial consideration for developing embedding spaces, potentially calling for a dual strategy in which some spaces are designed for generative models and others for discriminative models.

### Working in embedding space avoids decoding errors

Transforms assessed in latent space matched or outperformed those in decoded input-space in cancer Subtype Recognition tasks across all but the TCGA BRCA to Metabric experiment. This is generally expected for two reasons. First, encoding can produce a well-organized and more easily separable manifold. Second, decoding out of latent space reconstructs complete data representations, such as gene-expression profiles, a task substantially more challenging than preserving subtype-relevant structure. This introduces considerable error that operating in latent space avoids entirely. When the recovery of expanded input space data is unnecessary, operating in embedding space likely produces better performance than the decoded counterpart.

The exception, TCGA BRCA transformed to Metabric, reflects the absence of this separability advantage. Metabric’s Embedded Baseline exhibited worse Subtype Recognition than its Native counterpart, owing to an embedded manifold less separable than in its native space. Without the advantage from an easily separable manifold, decoding to complete representations recovered performance lost in Metabric embedding space, despite the uncertainty it presumably introduces. These factors suggest that when target embeddings preserve subtype structure at least as well as the native manifold, embedding space can be ideal for both classification tasks and as a target for transformation.

### Squared-error objectives can inflate apparent performance

Under imperfect correspondence, mappings optimized to minimize squared error, from least-squares scaling to models trained with mean squared error (MSE) loss, tend to compress points toward the global or class centroids relative to the target distribution^37^. This can shrink sample-level variation toward the centroids, producing tight, easily separable clusters with low pointwise error, misleadingly improving both Alignment Error and embedded Subtype Recognition. Because this compression preserves between-class structure at the expense of within-class variance, competitive classification performance alone cannot distinguish a faithful transformation from one that experiences this compression. Any downstream task contingent on within-class structure must then operate on a representation partially stripped of that variance. Decoding, already a substantial source of error, must, in turn, not only reconstruct complete data representations, but attempt to recover within-class heterogeneity lost in the compression.

Rotation with spread-matched scaling, as implemented here, is not subject to this effect. As the transform consists of an orthogonal rotation, a single uniform scalar fixing the source data’s overall spread to that of the target, and a translation onto the target distribution’s estimated centroid, it preserves the relative geometry of the embedding and cannot selectively concentrate samples toward the global or class centroids. This presents a tradeoff: the least-squares scalar minimizes pointwise error and may be advantageous when per-sample accuracy is prioritized, whereas spread-matched scaling preserves sample-level variation and is often better suited when downstream use is dependent on target distribution structure. In the intra-cohort experiment, the cost of this anticipated tradeoff proved inconsequential, as spread matching yielded higher Subtype Recognition without the expected significant increase in Transform Error. Although this cost may prove consequential in other settings, spread-matched scaling offers a sound default when downstream analyses depend on matching the target distribution’s structure.

### Cross-cohort transformation can exceed Native performance

Transforming the TCGA BRCA cohort into Metabric space, with and without decoding, achieved Subtype Recognition performance significantly beyond both cohorts’ Native and Embedded Baselines (Figure 3A). Exceeding both Embedded Baselines, in addition to the Native Baselines, suggests that the gain in performance arises from the projection of TCGA samples into Metabric embedding space, rather than the preservation of Native performance or the process of embedding alone. Decoding modestly extended the gain, consistent with the reduced separability of Metabric’s embedded manifold relative to in its native space. Because spread-matched rotation preserves the relative geometry of the TCGA BRCA embeddings, the gain in embedding space cannot have arisen from the transform condensing samples towards their class centroids. Instead, it reflects the ability of classifiers trained in Metabric’s space to separate TCGA BRCA samples, whose internal structure is left unchanged. This improvement is likely attributable, in part, to the larger Metabric training cohort, as classifiers in the TCGA-to-Metabric direction are trained on Metabric (Metabric n=1597 vs TCGA BRCA n=995; Her2: 223 vs 80) and evaluated on transformed TCGA samples. Rather than a confound, the cohort size effect reflects a practical use case of this approach. A smaller cohort can be transformed into the space of a larger, better-annotated one, enabling the use of classifiers trained there. Further, TCGA samples may carry signal that projection into Metabric space more effectively utilizes than TCGA’s own space. This improvement is not universal, however. In the Metabric-to-TCGA transform, performance fell beneath both Native Subtype Recognition baselines. These results establish rotation-based transformations as not only capable of reproducing Native performance, but, when the target space is well organized, exceeding it.

### Rotation-based alignment outperforms conventional methods in low-data regimes

Our input-space rotation-based transform substantially outperforms the traditional input-space FFNN on Subtype Recognition tasks in low data settings (Figure 4), which can be primarily attributed to a fundamental structural advantage. Because rotation with scaling is a constrained, relative distance and angle-preserving transformation, it retains the geometric relationship that classification tasks depend on. This preservation of structure is how alignment is achieved with few anchor points and why additional anchors beyond convergence provide minimal gains (Figure 2A, Figure 3A, Figure 3B, Figure 4A). This same mechanism explains why high Transform or Alignment Error, reflecting per-sample positional accuracy that cannot be eliminated unless the exact source-target relationship is perfectly isometric up to scale, does not directly impair performance (Figure 2C, Figure 2D, Figure 4A, Figure 4B). Structure not captured by rotation, scaling, and translation enforces a lower bound on the Alignment Error that additional anchors cannot overcome. This tradeoff of precise sample-level alignment for structural preservation is the advantage of this approach, specifically in low data regimes where Alignment Error is secondary to preserving embedding geometry. Feedforward neural networks must learn this alignment and manifold geometry jointly, requiring substantially more samples to achieve comparable performance in classification tasks. When utilizing a near-maximal training size input-space FFNN and the 400 anchor rotation, for the RNA to RPPA input-space transform, per-cancer Subtype Recognition performance is far more mixed than the aggregate would suggest (Figure 4C). In many cancers, the rotation-based approach matches or exceeds FFNN performance with an order of magnitude less paired training data. In these cases, where classification depends on geometric relationships between samples, rotation is a highly effective approach with substantially better data efficiency than the FFNN.

### Effect of anchor point counts on alignment robustness

Because the number of free parameters in Procrustes alignment scales with dimensionality, and the embedding space is orders of magnitude smaller than the input data space, fitting an expressive transformation in embedding space requires far fewer anchors than in input space. Interestingly, alignments were able to converge to produce useful translations of data, with both competitive RMSD and functional Subtype Recognition, using a lower number of anchor points than latent dimensions (Figure 2A, Figure 3A, Figure 3B). Because the Procrustes-based alignment has fewer anchor points than dimensions, constraining only as many degrees of freedom as there are anchors, the unconstrained dimensions can take effectively arbitrary values, rotating the entire space without changing the Alignment Error. Despite these unconstrained dimensions, alignments still produce satisfactory results and show no real improvement as additional dimensions are fixed. This indicates that the major information needed to convey many of these omics states is lower than the dimensionality of the models, and is organized into a subset of principal components, consistent with prior work demonstrating that transcriptomic states can be reconstructed with only 100-dimensional embedding spaces^2^. As long as the major principal components are aligned, rotation in the unconstrained dimensions does not seem to have a great effect on model accuracy. One could, nonetheless, conceive of tasks for which this would not be the case. For example, performance would expectedly degrade in tasks relying on genes whose variance is small and/or irrelevant to the transform.

While inconsequential to the direct transforms, this degeneracy has a further consequence when multiple transforms are applied in an attempt to chain together multiple embedding spaces. We considered 2-Hop or further compounded transforms by stacking multiple transformations, chaining together embeddings. In the direct alignment from one set of embeddings to a second, Ɛ_1_ → Ɛ_2_, the rotation in the unconstrained directions is arbitrary, rarely zeroing out in magnitude, and is carried through to the output as a residual. Because this residual carries little-to-no discriminative structure and is never the target of downstream evaluation, it does not seem to influence recognition tasks. In the 2-Hop transform Ɛ_1_ → Ɛ_3_ → Ɛ_2_, however, this is no longer the case. The output from the first alignment, rather than the true intermediate data, is the source from which the second Procrustes and scaling are computed. In turn, the second alignment can become partially fit to the first alignment’s residual, an artifact not necessarily reflecting meaningful biological signal, generally degrading the quality of the resulting transform. Because this residual is arbitrary, the final compounded transformation may not be equivalent to the direct transformation, or even to a compounded transformation computed under otherwise identical conditions. Practically, this introduces complications for any chained Procrustes alignments through an intermediate space, such as aligning multiple modalities through a shared reference or transforming an embedding across multiple datasets in sequence. Due to Reconstruction Error, we would expect this effect to be exacerbated by decoding and encoding between transforms. In some settings, the residuals, from imprecision rather than bias, may rarely happen to capture meaningful biological signal, actually improving performance. Given the unpredictability, irreproducibility, and degraded performance expected of these compounded transforms, we recommend making direct transforms wherever possible. For the basis of this behavior, please refer to Methods.

### The limits of linear alignments

The embedding alignment approach explored in this paper assumes that the embeddings being aligned, whether unimodal or multimodal, are related through a relatively simple linear transformation. In particular, rotation-based alignment requires the latent manifolds of each modality to have broadly similar geometric structure, thereby imposing a strong correspondence between modalities. Linear alignment methods along the multi-omic landscape are partially justified by the canonical step-wise flow of genetic information from DNA to RNA to protein. Although transcription and translation are subject to complex, non-linear regulation by diverse cellular covariates, a directional biological continuum links genomic loci to transcripts and their translated products. However, this assumption of linearity fails when extending multi-modal integration to modalities lacking a direct mechanistic mapping, such as histopathology imaging.

Histopathology latent representations fundamentally diverge from molecular embeddings in both geometry and topology. Foundation models like Prov-GigaPath^34^ generate high-dimensional latent spaces whose structures reflect immense model complexity, standing in sharp contrast to the lower-dimensional, continuous latent manifolds produced by standard autoencoders. Beyond structural differences, tissue imaging captures morphological and microenvironmental features that operate at scale levels distinct from molecular measurements, precluding any expectation of shared manifold topology or simple geometric correspondence.

More fundamentally, the bottleneck in multi-modal alignment is information-theoretic rather than purely geometric. Even if a mapping mechanism were sufficiently flexible to reconcile disparate manifold structures, the quality of alignment remains bounded by the mutual information shared between modalities. Because histopathology and molecular profiling capture non-identical aspects of the biological state, alignment methods must first quantify and isolate this overlapping signal, rather than attempting to force a correspondence between non-jointly observable, modality-specific variance.

### Future Directions

The supervised alignments featured in this work, where models rely on some number of matched samples to anchor transformations, represent the best possible scenario for alignment and latent space harmonization. This is, in effect, analogous to creating a dictionary of matched terms for language models, and works in multi-omics cohorts where identical specimens undergo multiple assays. Scaling this approach, however, requires addressing several critical areas. First, future methods must move towards unsupervised or weakly supervised alignment: because many cohorts do not have fully matched multi-omic or longitudinal data, future work must explore fully or partially unsupervised alignment strategies. Certain methods, such as adversarial domain adaptation^38^, coherent point drift^39^, and Gromov Wasserstein^40^ optimal transport, leverage either distribution-level matching or topology preservation rather than requiring strictly paired anchors. These approaches can discover underlying manifold correspondences by aligning the global shape or probabilistic distributions of disparate latent spaces, enabling cross-modal transfer and batch correction even when working with completely unpaired patient cohorts. Next, to improve performance, methods must consider mutual information bounds and disentanglement. As demonstrated by alignment attempts with histopathology information, cross-modal alignment is fundamentally bounded by the mutual information shared between disparate data types. Future frameworks must prioritize disentangling shared biological features from modality-specific variance. By isolating this shared signal prior to learning a transformation, alignment methods can avoid the pitfalls inherent in attempting to force false correspondences between disjoint feature spaces.

The linear-based methods outlined in this research represent a simple first-step framework for multi-modal biological data alignment. Despite representing a ‘simplicistic’ approach, these techniques are highly effective for some domains of data. This research also illuminates the bounds of these methods; being able to overcome these challenges will allow such alignment methodologies to be core elements of multi-modal discovery pipelines, allowing for true multi-modal transfer learning between heterogeneous biological data types and model families.

## Acknowledgments

This research was funded by NCI GDAN 5U24CA264007, NIH grant U54HG012517, and OHSU Knight Cancer Center for Biomedical Data Science (CBDS) Pilot Grant. The research reported in this publication used computational infrastructure supported by the Office of Research Infrastructure Programs, Office of the Director, of the National Institutes of Health under Award Number S10OD034224.

## Materials and Methods

### Dataset selection

We used TCGA RPPA, RNA, and methylation (HM450) data. TCGA RNA data were extracted from the BioMedical Evidence Graph (BMEG) system^41^. TCGA RPPA data, HM450 methylation data, HM450 probe manifest (reference file HM450.hg38.manifest.gencode.v36), and file metadata mapping Genomic Data Commons (GDC) file IDs to TCGA barcodes were obtained from the GDC API^11,42^. Cancer-type labels (gdan_labels.tsv) and BRCA PAM50 subtype mappings were obtained from the GDC CCG-TMP-2022 publication page [https://gdc.cancer.gov/about-data/publications/CCG-TMP-2022]. For all 3 modalities, only primary tumor samples were retained, with one sample per patient. Metabric^12^ was extracted from cBioPortal^43–45^ as an additional BRCA dataset, since its molecular subtyping shares the PAM50 signature with TCGA. TCGA PanCancer RNA data, the largest TCGA dataset acquired, contained 9844 samples, tracking the expression of 19077 genes. Of these, 8233 samples had a matched cancer type label, spanning 26 cancer types: BRCA (n=995), LGGGBM (n=571), KIRCKICH (n=556), HNSC (n=506), LUAD (n=500), UCEC (n=499), THCA (n=486), GEA (n=461), LUSC (n=460), COADREAD (n=449), BLCA (n=399), LIHCCHOL (n=378), OV (n=285), PRAD (n=273), SARC (n=191), CESC (n=177), PCPG (n=159), KIRP (n=155), TGCT (n=133), THYM (n=117), SKCM (n=97), ESCC (n=86), PAAD (n=76), ACC (n=76), UVM (n=74), MESO (n=74). TCGA RPPA data contained 487 proteins across 7559 samples, while the TCGA methylation data contained 482391 probes across 8361 samples (before zero-mask filtering). Metabric RNA data contained 1964 samples (after removing 16 samples with missing expression values) and 20603 microarray probes tracking gene expression of 20385 unique gene symbols, 17895 of which are shared with TCGA. Of these, 1597 samples carried one of the four PAM50 subtypes shared with TCGA: LumA (n=691), LumB (n=474), Basal (n=209), Her2 (n=223). Claudin-low, Normal-like, and unclassified (NC) samples were excluded: claudin-low is absent from TCGA, and unclassified samples lack a subtype call. Data, fetch scripts, and instructions are available in the embedding-rotation repo: https://github.com/EllrottLab/embedding-rotation.

### Dataset preprocessing

All data were preprocessed using tools in *EmbeddingKit* v0.5, available on PyPI as ‘embkit’. Before normalization or any further preprocessing, TCGA samples were deduplicated by truncating sample identifiers to 12-character patient barcodes and retaining the first occurring record for each patient. TCGA PanCancer RNA data were ExpMinMax normalized, or log transformed as *Y* = *log*_2_(*X* + 1) before being normalized with sklearn’s MinMaxScaler^46^,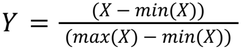. Metabric RNA and TCGA RPPA data were normalized using the standard MinMaxScaler alone, as Metabric was already log-transformed and quantile-normalized, and TCGA RPPA was already median-centered. Missing RPPA values were set to 0 before scaling. TCGA methylation, as a platform-normalized methylation array, uses β-values ranging between 0 and 1, unique from β commonly used to scale KL divergence in VAE training. Missing β-values were set to 0, and probes with zero or missing values in ≥5% (zero mask threshold 0.05) of samples were removed, leaving 383785 probes. β-values were inputted directly into models without scaling.

TCGA RNA data were randomly split into 2 disjoint, near-evenly sized gene expression sets *GeneSet_A* and *GeneSet_B* (A: 9538 and B: 9539) using five independent seeds (42, 123, 456, 789, 101112; hereafter, the standard seed set), producing one gene-set partition per seed for the intra-cohort gene split rotation experiments. Because these experiments evaluate imputation of an entire target gene set, all genes were retained rather than discarding a single gene to perfectly equalize set sizes. To create overlapping gene split sets for imputation benchmarking, TCGA RNA data were split with the same randomized procedure, sweeping the percentage of genes shared between sets (10%, 25%, 50%, 75%, 90%), using 25 seeds (42, 123, 456, 789, 101112 and 1–20). Both overlapping sets were fixed at 9538 genes, with overlap expressed as a percentage of each set’s size, so that gene overlap is the only factor varied and the shared fraction is identical in both sets. As a result, genes outside both sets were excluded, with the number of excluded genes increasing with overlap from 955 genes at 10% overlap to 8585 genes at 90%. The disjoint gene split partitions used to assess the complete imputation cannot be utilized as a 0% overlap level, as they contain no shared genes for the within-level comparison and were generated with 5 rather than 25 seeds.

For the cross-cohort (platform) experiments, TCGA data were subset to the 995 BRCA samples, matching Metabric, prior to ExpMinMax normalization. This BRCA subset contained four cancer subtypes: LumA (n=535), LumB (n=205), Basal (n=175), Her2 (n=80). For the cross-cohort linear re-scaling and EBN+ comparison, because neither approach can impute data or rescale features with variance approaching zero, the TCGA and Metabric datasets were further subset to contain only common genes whose 10th-90th percentile range exceeded an epsilon of 0.001 in both cohorts (see linear re-scaling, below). This reduced each dataset, first to 17895 common genes, then to 17308 genes for comparison after near-zero quantile filtering. All methods were scored on this reduced set of 17308 genes. The rotation-based transforms, however, used the standard cross-cohort AEs trained on each cohort’s complete gene set, with decoded outputs subset to the 17308 genes before scoring.

In the cross-modality experiment involving RNA, RPPA, and methylation, TCGA data were pared down to the intersection of samples across the three datasets. This subset yields 5211 samples across 25 cancer types, excluding OV, which is not present in the methylation data: BRCA (n=575), LGGGBM (n=419), THCA (n=360), KIRCKICH (n=343), HNSC (n=338), BLCA (n=331), GEA (n=316), LUAD (n=315), UCEC (n=311), COADREAD (n=288), LUSC (n=248), PRAD (n=203), LIHCCHOL (n=187), SARC (n=162), CESC (n=123), KIRP (n=117), TGCT (n=104), THYM (n=85), SKCM (n=83), PCPG (n=75), ESCC (n=69), MESO (n=53), PAAD (n=50), ACC (n=44), UVM (n=12). For the cross-modality experiment involving RNA and RPPA, but not methylation, we opted to use the most complete TCGA set possible, subsetting to the intersection of RNA and RPPA only. This subset yields 6142 samples across 26 cancer types: BRCA (n=802), KIRCKICH (n=503), LGGGBM (n=453), UCEC (n=397), THCA (n=360), COADREAD (n=356), GEA (n=354), LUAD (n=354), HNSC (n=338), BLCA (n=331), LUSC (n=302), OV (n=223), PRAD (n=203), LIHCCHOL (n=187), SARC (n=162), CESC (n=123), KIRP (n=119), TGCT (n=104), THYM (n=85), SKCM (n=83), PCPG (n=75), ESCC (n=69), MESO (n=53), PAAD (n=50), ACC (n=44), UVM (n=12).

### Model structure and training

Models were VAEs and AEs created in PyTorch^47^ and trained using Adam^48^, with a MSE reconstruction loss, a learning rate of 1e-4, a batch size of 256, and ReLU hidden activations. In total, 470 models were implemented in *EmbeddingKit* v0.5, as described below. Unless otherwise stated, models were built with a sweep of seven latent dimensions (64, 128, 256, 512, 768, 1024, 1280), β=0, and without sampling. All models trained on RNA features used encoder layer sizes of 5120 and 2048 and decoder layer sizes of 2048 and 5120. We built 70 gene split AEs (TCGA-SET<A|B>-RNA-AE-<dim>-<seed>) from the gene split sets of the full pan-cancer TCGA RNA set, using 300 epochs, across the 5 gene split seeds (42, 123, 456, 789, 101112; each seed set both the gene partition and the model training seed). We built 80 Betascan VAEs (TCGA-SET<A|B>-RNA-VAE-512-<seed>-B<β>) from the gene split sets, using 512 latent dimensions, 300 epochs, and sampling, across the 5 gene split seeds (42, 123, 456, 789, 101112; each seed set both the gene partition and the model training seed) and eight β values (0, 1e-6, 1e-5, 1e-4, 1e-3, 1e-2, 1e-1, 1). We built 250 imputation-benchmarking AEs (TCGA-SET<A|B>-RNA-AE-512-<seed>-O<pct>) from the matching overlapping gene split sets, using 512 latent dimensions and 300 epochs, across 25 seeds (42, 123, 456, 789, 101112, and 1–20; each seed set both the overlapping gene partition and the model training seed) and five overlap percentages (10%, 25%, 50%, 75%, 90%). We built 35 seed rotation AEs (TCGA-BRCA-RNA-AE-<dim>-<seed>) from the BRCA subset of TCGA RNA, using 350 epochs, across 5 random seeds (42, 123, 456, 789, 101112). We built 7 cross-cohort AEs (TCGA-BRCA-RNA-AE-<dim>) from the BRCA subset of TCGA RNA, using 350 epochs. We built 7 cross-cohort AEs (META-RNA-AE-<dim>) from the full Metabric RNA set, using 350 epochs, totaling 14 cross-cohort AEs. We built 7 cross-modality AEs (TCGA-RNA-AE-<dim>) from the full pan-cancer TCGA RNA set (not the BRCA subset), using 350 epochs. We built 7 cross-modality AEs (TCGA-RPPA-AE-<dim>) from the full TCGA RPPA set, using encoder layer sizes of 512 and 512, decoder layer sizes of 512 and 512, and 350 epochs. We built 7 cross-modality AEs (TCGA-METH-AE-<dim>) from the full TCGA methylation set, using a single encoder and decoder layer size of 2400, and 350 epochs, totaling 21 cross-modality AEs. All VAEs and AEs were trained on all available samples of their respective datasets without labels, and models without a seed in their name were trained with a fixed seed (42). Because classifier train/test splits were applied only to downstream embeddings, held-out samples were seen, without labels, during AE training. This is not a label leak, as labels are only utilized by downstream classifiers.

While the number of parameters is typically used as a convention for model naming, e.g. BF-93M for the BulkFormer model with 93 million parameters, we denote our model names using the size of the embedding spaces. Because the different modalities have vastly different feature sizes, the scale of parameters used in the models can change drastically, e.g. TCGA-RNA-AE-512’s encoder contains ∼110M parameters, while TCGA-RPPA-AE-512’s encoder has ∼1M and TCGA-METH-AE-512’s encoder has ∼924M.

### Alignment anchor selection

In semi-supervised alignment, samples are compared via Spearman rank correlation values. These values must be organized into a bipartite graph with exclusive assignment, meaning that there can be, at most, one anchor alignment for every point in both datasets. The set of pairs is optimized to maximize correlation using ‘linear_sum_assignment’ from SciPy^49^ that solves the linear sum assignment problem^50^ using a modified Jonker-Volgenant algorithm-based implementation. In anchor selection, anchors are drawn at random, without replacement, from the full set of Spearman-matched pairs. Because these anchor pairings are inferred from the Spearman correlation, their use does not directly incorporate ground-truth labels or true sample correspondence into anchor selection, so semi-supervised anchors are not held out from evaluation. In the supervised alignment, anchor pairs are instead formed from known matching samples across datasets. Supervised anchors are sampled at random, without replacement, from the training partition, keeping them disjoint from evaluation samples to prevent information leak and performance inflation.

### Standard transformations assessed

We assess 2 standard transformations, named by the space in which the transformed output is evaluated: the input-space transformation and an intermediate embedding and alignment, or embedding-space, transformation. Initially, source and target data are encoded using their respective encoders, projecting each into its own latent space. The embedded source data is then aligned to the target data using orthogonal Procrustes with scaling and translation on the selected anchor set. This aligned latent representation is the final embedding-space transform. For the input-space transformation, the encoded and aligned source data is additionally passed through the target decoder, expanding the source data into the target input space.

### Alignment via rotation and scaling with orthogonal Procrustes

This method models the alignment of two embeddings, a source matrix Ɛ_1_ and target matrix Ɛ_2_, as an exact orthogonal rotation *Q*, applied after anchor mean-centering and followed by a global scale factor and translation (defined below). Ɛ_1_ and Ɛ_2_ each have samples as rows and *d* columns, where *d* is the dimensionality of the latent space. *Q* denotes the exact orthogonal rotation relating Ɛ_1_ and Ɛ_2_, while 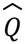 denotes approximation of the exact rotation *Q* using only the *N* anchor pairs. 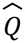 (and *Q*) is orthogonal, meaning that its columns and rows form an orthonormal basis of ℝ^*d*^, such that 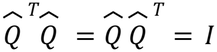 and the inverse of the rotation restores the source data orientation. We further constrain 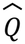 to be a proper rotation matrix, such that 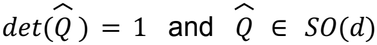. This prevents 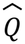 from containing reflections and restricts 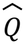 to proper orientation-preserving right-handed rotations, whereas the unconstrained solution permits both rotations and reflections. Prior to alignment, a set of *N* corresponding anchor pairs is selected from Ɛ_1_ and Ɛ_2_, as outlined above. These matched points are arranged into the matrices *X, Y* ∈ ℝ^*N* × *d*^, where *X* contains the points from Ɛ_1_, *Y* contains the points from Ɛ_2_, each row is indexed as *i* = 1,…,*N*, and each column (latent dimension) is indexed as *j* = 1,…,*d*. Before fitting, both sets of anchors are anchor mean-centered at the origin to remove translation from the fit. 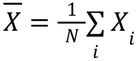 and 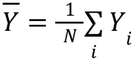 denote the centroids of the anchor matrices *X* and *Y*. Centroids are row vectors, broadcast across rows when added to or subtracted from a given matrix. All fitting is performed on anchor-centered matrices *X_c_* and *Y_c_* where 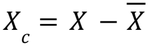 and 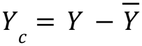. With these constraints, the rotation to align *X*_c_ onto *Y*_c_ is an optimization problem 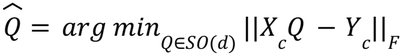 where 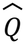 is the orthogonal alignment matrix, with orthonormal columns and rows, minimizing the distance between *X*_*c*_ and *Y*_*c*_. ||*A*||_*F*_ is the Frobenius norm of matrix *A*, defined as 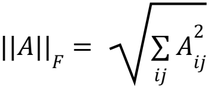. This is solved in closed form via the SVD of 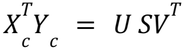, giving 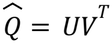, following the standard orthogonal Procrustes solution^8^. To enforce 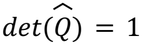, if the resulting 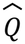 has negative determinant, the sign of the last row of *V*^*T*^ is flipped and 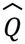 is recomputed, restricting the solution to *SO*(*d*). 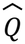 is orthogonal by construction for any anchor set, with anchor selection only affecting how closely 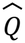 approximates the exact rotation *Q*.

After 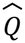 is computed, we calculate a global scale factor 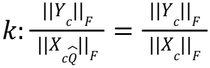 which rescales the rotated source anchors to match the target anchors. Because 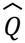 is orthogonal, 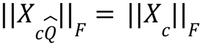. After scaling, the columns of 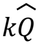 remain mutually orthogonal but are no longer orthonormal, each having length *k* rather than 1, such that 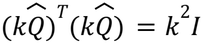. The scaled rotation preserves angles and relative distances, while uniformly scaling all distances by *k*. We utilize this approach rather than the least-squares scale 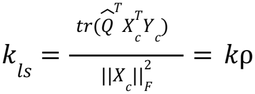 to avoid scaling by 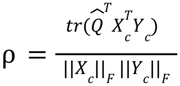, the correlation between the rotated source and target anchors. When anchor correspondence is imperfect, ρ < 1 and rotated source points are pulled toward the target centroid. This optimizes squared error, but compresses the aligned distribution relative to the target, degrading downstream classification^17^. Under perfect correspondence, when a perfect rotation and scaling from source onto target is attainable (ρ = 1), these scaling methods are identical. The centered alignment from *X*_*c*_ approximating *Y*_*c*_ as 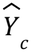 becomes 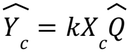. The final alignment from *X*_*c*_ approximating *Y* as 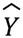, restoring the target centroid and completing the alignment, becomes 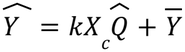. The complete alignment is formally a similarity transformation consisting of an orthogonal rotation, uniform scaling, and translation^18^, preserving angles and relative distances, but not absolute distances. Because the alignment is linear between mean-centered embeddings, with translation only moving anchor centroids to and from the origin without altering embedding geometry, we refer to it as a linear transformation. This final transformation, fit on *N* anchor pairs, is then applied to the full source embedding to map Ɛ_1_ onto Ɛ_2_, 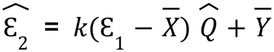. Equivalently, to map an individual point *x*_*p*_ ∈ Ɛ_1_ onto *y*_*p*_ ∈ Ɛ_2_, 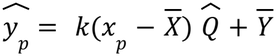.

### Compounded vs direct alignment

In addition to the direct alignment described above, we also consider a compounded, or in our case, 2-Hop alignment. An analogous *Z* ∈ ℝ^*N* × *d*^, is also defined, where *Z* contains the points from a third embedding, Ɛ_3_, with rows corresponding to the same *N* anchors, and is anchor mean-centered as 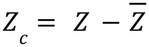. Subscripts on *k* and 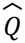 denote the anchor pair each is fit on, such that 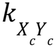 and 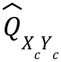 are the direct *k* and 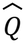 from *X*_*c*_ onto *Y*_*c*_. Here, we first align *X*_*c*_ onto a centered intermediate *Z*_*c*_,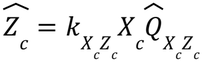, and then align 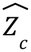 onto *Y*_*c*_, 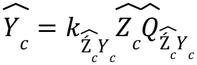, instead of directly aligning *X*_*c*_ onto *Y*_*c*_, 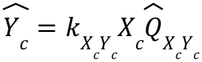. The 2-Hop alignment, aligning Ɛ_1_ to Ɛ_2_ through Ɛ_3_, therefore becomes 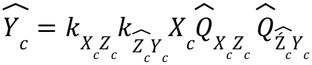. Because 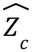 is computed from a centered *X*_*c*_, its anchor centroid is 0. The intermediate translation (adding 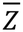 after the first transform and removing the anchor centroid of 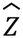, which equals 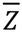, before the second) therefore cancels exactly, and only the target centroid is restored: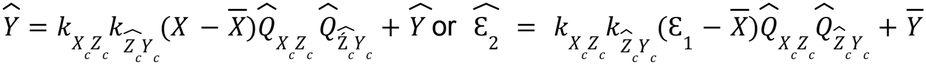. Note that the rotation matrix 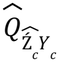 and scalar 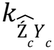 are computed with 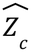, the alignment of *X*_*c*_ onto *Z*_*c*_, rather than original *Z*_*c*_. When the anchor matrices are full rank (*N* − 1 ≥ *d*, as centering removes one rank), because *k* is a scalar, 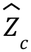 is a scaled rotation of *X*_*c*_, and the composition collapses directly to the direct alignment: 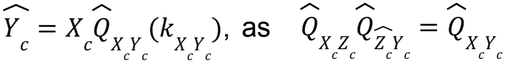 and 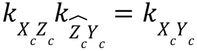. However, this rotation identity, on which transitivity depends, does not hold with fewer anchors than latent dimensions (*N*-1< *d*), as is typical for this approach. In this case, 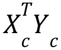 is rank-deficient, and the singular vectors of its d-N+1 zero singular values are not determined by the anchors, so SVD completes these remaining directions arbitrarily and independently in each fit. The scale identity holds for any number of anchors, so the direct and 2-Hop alignments differ only in rotation. Though the compounded alignment is structurally transitive, this artifact of SVD numerically breaks transitivity, and the direct and compounded alignments are not expected to be identical.

### Singular value decomposition with rank-deficient embeddings

Orthogonal Procrustes is solved using the singular value decomposition, or SVD, of the cross-covariance matrix. In *EmbeddingKit*, when this matrix is rank-deficient, computing the SVD will seldom produce a singular value equal to zero. Instead, these values are often returned as floating-point values indistinguishable from zero due to numerical imprecision. This is a property of NumPy’s^*51*^ linalg.svd floating-point SVD function rather than a design choice specific to *EmbeddingKit*. As these singular values approach zero, the corresponding singular vectors can become increasingly ill-defined and rotate arbitrarily without affecting decomposition validity. The resulting rotation matrices may therefore differ, while achieving equivalently correct solutions to orthogonal Procrustes. Though generally inconsequential for a direct alignment, this variability is accounted for by repeating each experiment across independent random seeds and incorporating seed-level variability into the reported results, as each seed draws a distinct anchor set.

### Quantile linear rescaling

Quantile linear rescaling maps the source’s 10th and 90th percentiles onto the target’s corresponding percentiles, aligning the two distributions’ central range while remaining robust to extreme outliers beyond the inner-percentile range. For each feature, we compute the 10th and 90th percentiles, denoted lower and upper, of the source and target distributions. Genes are then filtered using the interquantile spread, discarding any at or below epsilon 0.001. These genes are effectively constant across samples and would either error out or explode during rescaling due to division by zero or a near-zero value. Here, we set epsilon as an arbitrary buffer to prevent that failure. A scale factor and shift term are then derived to map the source percentile’s range onto the target’s percentile range: 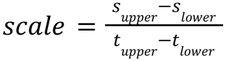 and 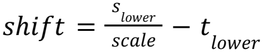 where *s* and *t* are source and target, respectively. Source values (*x*) are then rescaled: 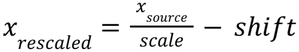 [https://github.com/NCICCGPO/gdan-tmp-models/blob/main/tools/quantile_rescale.py]

### MBatch EBN+ correction

EBN+ is an empirical Bayes (ComBat-type [PMID: 16632515]) correction that maps source data onto fixed target data using estimated per-gene location and scale batch effects derived from replicate sample pairs, analogous to the anchor pairs used for rotation. Because TCGA and Metabric share no patients, Spearman-matched anchor pairs serve as pseudo-replicates. EBN+ was run unmodified through the MBatch R package v2.1.0^25^ with parametric priors and zero-correction disabled, as MinMax normalization placed a zero at every gene’s minimum, rather than at a left-censored detection limit.

### Shared transform evaluation metrics

Alignment Error is computed as the RMSD, in embedding space, between the transformed source dataset and the target dataset, averaged across seeds/folds. Transform Error is computed identically but in input space (decoded), as the mean RMSD between the input-space transformed source data and the raw target data, averaged across seeds/folds. Reconstruction Error is computed as the mean RMSD between the target data after encoding and decoding, or reconstructed, and the raw target data, averaged across seeds/folds. Subtype Recognition is computed as the unweighted mean balanced accuracy (BA) of subtype classifiers, trained on the target dataset, applied to the transformed dataset, averaged across seeds/folds/cancers. Subtype Recognition is macro-averaged so that each cancer contributes equally, regardless of size. Baseline Subtype Recognition is computed as the mean across-seed held-out Subtype Recognition achieved by classifiers trained and evaluated directly on target data (trained on training and scored on held-out split). The Embedded Baseline Subtype Recognition uses classifiers trained on the target embeddings while the Native Baseline uses classifiers trained on the target’s original feature space. In intra-cohort and cross-modality experiments, where true sample correspondence exists, Subtype Recognition and RMSD are computed only on non-anchor samples. In fold-based experiments, each sample is scored using the alignment from the fold in which it was held out, and in anchor learning curves, both are scored on each split’s held-out test samples. In cross-cohort experiments, source and target cohorts lack true correspondence, so Subtype Recognition is computed on all labeled source samples and RMSD over all Spearman-matched pairs, including anchors. All-anchor ceilings, by design, use every sample as an anchor. Metrics computed without stochastic components are deterministic, given the trained models, and are reported without variance. Unless otherwise noted, results at a fixed condition (per latent dimension, β value, cancer type, or transfer method) are reported as mean ± SD across replicates, describing run-to-run variability. Learning curves and tested differences are reported as mean ± SEM, describing the precision of the estimated mean. In both cases, lower-level variation (e.g., cancer type, fold or split, classifier, and anchor repeat) is first averaged within each replicate before spread is computed across replicates.

### Intra-cohort gene split experiments

*GeneSet_B* samples were partitioned via stratified 5-fold cross-validation for each of the 26 TCGA RNA cancer types defined by the Genome Data Analysis Network (GDAN) subtype labels for both the betascan and fixed-anchor experiments. The imputation benchmarking experiments used the overlapping gene sets with corresponding AE pairs. The target set samples were partitioned via stratified 5-fold cross-validation (mirroring the betascan and fixed-anchor experiments) for the imputation benchmarking experiments, with anchors drawn from each fold’s training partition and evaluation performed on each held-out test partition. For the anchor learning curve experiment, *GeneSet_B* samples were instead partitioned via 10 repeated stratified 80/20 train/test splits (one split per index, identical across seeds). This split structure is shared across all anchor learning curve experiments, as disjoint 5-fold partitions cannot be formed for every subtype in the cross-modality cohort, and fixed splits hold the train/test partitions constant across seeds, and classifiers constant across anchor counts within each seed, isolating alignment performance. We use 10 independently drawn splits rather than 5 to increase the number of held-out evaluations pooled at each swept anchor count. These splits may overlap substantially for sparse subtypes, approaching pseudo-replication. However, because splits are averaged within a seed before computing SEM, this overlap does not inflate the number of replicates. Cancer subtype classifiers were trained on the *GeneSet_B* training partition within each split using scikit-learn’s RandomForestClassifier with default hyperparameters. Classifiers were trained independently for the input-space and embedding-space feature representations. In the fixed-anchor experiment, seeded classifiers are trained such that, for a given seed, a new embedding space classifier is trained for each tissue, fold, and latent dimension. The input-space classifier, which does not depend on latent dimension, is trained once per tissue and fold and evaluates both the input-space transform and the *GeneSet_B* reconstruction (along with Baseline performance). In the betascan experiment, a single classifier (embedded representation only) is trained per tissue, fold, β, and seed. This yielded 5200 classifiers for the Betascan experiment (26 cancers x 5 folds x 8 β x 5 seeds), 5200 classifiers for the fixed-anchor experiment, (26 cancers x 5 folds x 5 seeds x [7 embedding space + 1 input space] representations), and 1300 classifiers for the anchor learning curve experiment (26 cancers x 10 splits x 5 seeds; one fixed set of 10 per cancer per seed, trained on GeneSet_B’s data), along with 1300 matching chance-baseline DummyClassifiers. Imputation benchmarking requires no classifiers, as only Transform Error is assessed. Here, anchors were assigned using the supervised approach.

For the anchor learning curve experiment, using each of the prepared gene split sets and TCGA-SETA/SETB-RNA-AE pairs, we swept 19 anchor counts (10–90 in steps of 10 and 100–1000 in steps of 100), randomly selected without replacement, evaluating the input-space transform across the 5 standard seeds. Anchor selection was repeated 10 times independently at each anchor count per split to average out sampling variance. We collect Subtype Recognition and Transform Error at each anchor count, both scored on each split’s held-out test samples, and Native Baseline Subtype Recognition (independent of anchor count), each pooled across all cancer types. Gene sets and classifiers were fixed per-seed across anchor counts and AE sizes, isolating alignment performance. For the top-performing latent dimensionality at 400 anchors, we test whether Subtype Recognition differs from Baseline Subtype Recognition via a paired t-test matched by seed (scipy’s ttest_rel) across the 5 seeds, as each seed’s Baseline is computed with that seed’s gene split set and classifiers. All values above are reported with SEM across the 5 seeds (gene set, classifier, split variation averaged out within each seed). A uniform-random DummyClassifier trained and evaluated on the same splits as the Subtype Recognition classifiers provided a chance-level floor to demonstrate improvements provided by the rotation-based approach.

The betascan experiment swept 8 β values x 5 seeds, with latent dimension fixed at 512. For each combination, 400 anchors were selected at random from the training set without replacement, and per-tissue stratified k-fold splitting was performed with shuffling. Across β values, we collected mean Alignment Error, Subtype Recognition, and Embedded Baseline Subtype Recognition from the embedding-space transform. Independent of the transform type, we collected Reconstruction Error and mean active units, calculated as the mean, across seeds, of the proportion of latent dimensions whose activation variance across samples exceeds a threshold of 10 ^−2^. That is, 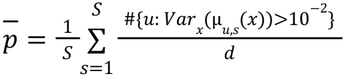 where *Var*_*x*_ denotes variance across samples, *x* denotes the source set, *S* denotes the number of seeds (5), and *u* denotes the embedding dimension index^22^. Unless otherwise noted, all values above are reported as mean ± SD across the five seeds.

In imputation benchmarking, we swept each of the prepared overlapping gene split sets and TCGA-SETA/SETB-RNA-AE-512 overlap model pairs (10%, 25%, 50%, 75%, 90%), using 400 anchors randomly selected without replacement, across 25 independent seeds (5 original seeds plus 20 additional seeds, 1-20). We test whether imputed vs. overlapping Transform Error differs at each level of gene overlap, paired across seeds via a paired t-test (scipy’s ttest_rel), Bonferroni-Holm-corrected across the 5 overlap levels.

The fixed-anchor experiment swept 7 latent dimensionalities (64, 128, 256, 512, 768, 1024, 1280) of the TCGA-SETA/SETB-RNA-AE pairs, using 400 anchors randomly selected without replacement, and evaluated the embedding-space transform, input-space transform, and GeneSet_B reconstruction independently across the five standard seeds. The reconstruction of *GeneSet_B* was used to generate reconstructed Subtype Recognition and Reconstruction Error statistics. We collected Subtype Recognition, Alignment (*embedding-space*) and Transform (input-space) Error, Native and Embedded Baseline Subtype Recognition, and Reconstruction Error. Because an alignment is fit once per seed and fold and applied across all cancers, per-cancer results (Figure 2E) are not statistically independent within a fold. We test whether transform Subtype Recognition differs between the input and embedding-space variants via paired t-tests (scipy’s ttest_rel), pooled across latent dimensions (each seed’s 7 per-dimension values averaged, then paired across the 5 seeds), and per latent dimension across the 5 seeds, Bonferroni-Holm corrected across latent dimensions for the per-dimension tests^49^. We also test whether transform’s Subtype Recognition loss differs from reconstruction-induced loss, and whether transform loss differs from 0 (no loss), via a paired t-test and a one-sample t-test (scipy’s ttest_rel and ttest_1samp, respectively), at 512 latent dimensions, Bonferroni-Holm corrected across the 2 comparisons. At 512 latent dimensions, we also test whether the input-space transform’s Subtype Recognition and Transform Error differ between the spread-matched and least-squares scale factors. Isolating the scale factor by utilizing the same rotation and anchors, we test using paired t-tests (scipy’s ttest_rel) across the 5 seeds. Per-dimension (Figure 2C, Figure 2D) and per-cancer (Figure 2E) values are reported as mean ± SD across seeds, and test results as mean difference ± SEM (cancer/ fold/ classifier variation is averaged out within each seed).

### Cross-cohort/ platform experiments

Native cohort classifiers used for TCGA and Metabric baseline performance were trained and evaluated using an 80/20 held-out split. Folds for the seed rotation experiment were generated via stratified 5-fold cross-validation on BRCA subtype labels. The anchor learning curve target cohort samples were partitioned via 10 repeated stratified 80/20 train/test splits (one split per index, identical across seeds), mirroring the gene split anchor learning curve. Because TCGA and Metabric are disjoint cohorts, anchor and evaluation samples were not held out in the same sense as the gene split fold structure. Accordingly, anchors were drawn once per repeat from the matched anchor pool rather than from each split’s training partition, and each alignment was evaluated by all 10 target-cohort classifiers. For each transfer direction, classifiers were trained on that direction’s target cohort using scikit-learn’s RandomForestClassifier with default hyperparameters. This yielded 5 embedding space classifiers for the seed rotation experiment (1 Cancer x 5 folds x 1 dataset), 800 classifiers for the anchor learning curve experiment (5 seeds x 10 splits x 2 datasets x [7 embedding space + 1 input space] representations), 4 classifiers for the BRCA UMAP experiment (one Embedded Baseline and one transform classifier each for TCGA BRCA encoded and Metabric encoded, held fixed), 2 classifiers for the equivalent input-space transform (TCGA BRCA and Metabric), and 2 classifiers for the rescaling and EBN+ vs rotation comparison experiments (TCGA BRCA and Metabric, held fixed, shared across both comparisons). Here, anchors were assigned using the semi-supervised approach, except in the seed rotation experiment, where both AEs embed the same samples. In this experiment anchors were assigned using the supervised approach.

TCGA seed-to-seed rotation testing utilized the TCGA BRCA dataset with the TCGA-BRCA-RNA-AE-512-<seed> models. For each of the 4 source seeds (123, 456, 789, 101112), that AE’s embedding was aligned to the TCGA-BRCA-RNA-AE-512-42 (seed 42) reference target embedding using the entire fold’s training partition as anchors. With classifiers trained on seed 42’s embeddings and held fixed per fold, we collect Subtype Recognition for the reference seed’s held-out embeddings (Baseline) and for each source seed’s rotated held-out embeddings. We test whether rotated into-reference-seed Subtype Recognition differs from the reference seed’s own Embedded Baseline Subtype Recognition, via a one-sample t-test (scipy’s ttest_1samp) on the 4 per-seed mean differences (rotated minus reference, averaged across the 5 folds within each seed), as seeds are the independent replicates. For the reference model, TCGA-BRCA-RNA-AE-512-42, values are reported as mean ± SD across its 5 folds. For the rotated group, values are reported as mean ± SD across all 20 seed and fold combinations pooled (fold and seed variability unseparated).

Quantile scaling vs rotation benchmarking used the cross-cohort linear re-scaling datasets, for each direction (TCGA BRCA to Metabric and Metabric to TCGA BRCA), to evaluate three transform methods: quantile linear rescaling, input-space transform utilizing all Spearman matched sample pairs as anchors, and input-space transform utilizing 400 anchors randomly selected without replacement. For the TCGA-to-Metabric and Metabric-to-TCGA input-space transforms, we utilized TCGA-BRCA-RNA-AE-512 with META-RNA-AE-512, and TCGA-BRCA-RNA-AE-256 with META-RNA-AE-256, respectively. Quantile rescale and max anchor approaches were run once, as they are deterministic. The 400-anchor transform was run across 20 seeds to account for the effect of anchor selection. We collected Subtype Recognition and Transform Error for each of the 3 methods and tested whether the across-seed rotation values differ from the deterministic quantile-rescale value, per direction and per metric, via one-sample t-tests (scipy’s ttest_1samp), Bonferroni-Holm corrected within each metric across the 2 directions. All non-deterministic rotation-based approach values are reported as mean ± SD across 20 seeds (classifiers fixed per direction).

EBN+ vs rotation benchmarking used the same cross-cohort linear re-scaling datasets, directions, and models as the quantile comparison, with TCGA-BRCA-RNA-AE-512 with META-RNA-AE-512 for the TCGA to Metabric transformation, and TCGA-BRCA-RNA-AE-256 with META-RNA-AE-256 for the Metabric to TCGA transformation. For each of the 20 seeds, the same 400 randomly selected anchor pairs were used to fit both the rotation and the EBN+, determined using all Spearman-matched pairs. We collected Subtype Recognition and Transform Error for each method. As both methods share each seed’s anchors, we test whether rotation and EBN+ performance differs, per direction and per metric, via paired t-test matched by seed (scipy’s ttest_rel), Bonferroni-Holm corrected within each metric across the 2 directions. Values are reported as mean ± SD across 20 seeds (classifiers fixed per direction). Rotation values were recomputed for this comparison and differ negligibly (<0.0001) from those of the quantile comparison.

The cross-cohort anchor learning curve experiment mirrored the experimental setup of its gene split counterpart using TCGA-BRCA-RNA-AE / META-RNA-AE pairs. For each direction (TCGA BRCA to Metabric and Metabric to TCGA BRCA), we swept 18 anchor counts (10–90 by 10, 100–900 by 100), randomly selected without replacement, evaluating both the input-space and embedding-space transforms across the 5 standard seeds (seed varies classifier training and anchor sampling, with each direction using a single TCGA-BRCA-RNA-AE / META-RNA-AE pair per latent dimensionality). We collected Subtype Recognition for both transforms and Transform Error at each anchor count in the input-space transform. Native and Embedded Baseline Subtype Recognition was assessed for the input-space and embedding-space transforms, respectively, each with its own set of 10 target-cohort classifiers (trained on raw features and embeddings, respectively), held fixed per seed across anchor counts and repeats to isolate alignment performance. All values above are reported with SEM across the seeds (split, classifier, and anchor/repeat variation averaged out within each seed). For each direction’s top-performing latent dimensionality (512, 256), we test whether Subtype Recognition at 400 anchors differs from the target and source cohort Native and Embedded Baseline performance, for both transforms, and whether the embedding-space transform differs from the input-space transform, via paired t-tests matched by seed (scipy’s ttest_rel) across the 5 seeds, as each seed’s baselines are computed with that seed’s own classifiers. Because all seeds share a single AE pair, these tests capture variability from anchor selection and classifier training and are Bonferroni-Holm corrected across the 9 comparisons within each direction. The source cohort’s Native and Embedded Baseline Subtype Recognitions were obtained from the independently trained classifier set of the opposing transform direction, under the same seeds.

The BRCA UMAP experiment used the same TCGA BRCA and Metabric datasets, 400 anchors randomly selected without replacement, TCGA-BRCA-RNA-AE-512 with META-RNA-AE-512 for the TCGA to Metabric transformation, TCGA-BRCA-RNA-AE-256 with META-RNA-AE-256 for the Metabric to TCGA transformation, and TCGA-BRCA-RNA-AE-1024 with META-RNA-AE-1024 for the joint UMAP projection. After fitting each unaltered cohort to its own UMAP projection, each cohort was aligned to its opposing cohort and plotted in that target cohort’s UMAP space. A joint UMAP projection was then fitted on TCGA BRCA and Metabric encoded data, with embedding-space transformed data plotted over true data. Subtype Recognition is assessed for the *embedding-space* transform using a single classifier, and is not comparable to Subtype Recognition metrics reported elsewhere. Recall across the transform process was calculated to track fidelity of subtype prediction.

### Aligning models with different size and complexity

We compared embeddings from BulkFormer^30^, a pretrained bulk RNA-sequence foundation model released at 5 checkpoint sizes. We ran each frozen checkpoint on log1p(TPM) expression over BulkFormer’s fixed 20,010-gene vocabulary (genes absent from a sample padded with -10). The model outputs embeddings via mean-pooling gene hidden-states, resulting in embedding sizes of 128, 256, 512, 640, and 640 for the 37M, 50M, 93M, 127M, and 147M checkpoints, respectively. Every source/target pair among the checkpoints was matched to a common working dimension before alignment. Because all BulkFormer sizes have fixed output dimensionalities, pairs used the respective dimensions directly, with the lower-dimensional side being zero-padded up to the higher dimension before alignment. These padding columns carry no information as they are zero-padded.

Alignment utilized 5 seeds (42/123/456/789/101112) across 3 tissue-stratified folds (scikit-learn StratifiedKFold, shuffled), drawn from one shared fold assignment computed on the master cohort so every pair’s train/test membership could be traced back to the same per-seed, per-tissue split. Within a fold, up to 400 anchor patients (fewer only if that fold’s training pool was smaller) were sampled without replacement from that fold’s pooled training patients across all 25 TCGA-derived tissue groupings combined. Procrustes with scaling was fit once per (pair, dim, seed, fold) from those anchors and applied to every sample in the fold across all tissues.

For evaluation, one scikit-learn RandomForestClassifier (using default hyperparameters, random_state = seed + fold index) was trained per seed x fold x tissue on the target checkpoint’s training embeddings to predict TCGA molecular subtype. Classifiers were scored on held-out sets: Embedded Baseline Subtype Recognition (scoring the target’s own test embedding) and transfer Subtype Recognition (scoring the Procrustes-transferred source embedding). Δ Subtype Recognition is defined per row as transfer Subtype Recognition minus Embedded Baseline Subtype Recognition. This produced 7,500 classifiers (20 pairs x 5 seeds x 3 folds x 25 tissues) for the BulkFormer-only comparisons. A no-rotation control, where the source is zero-padded no alignment (rotation, scaling, or translation) was applied, provided a chance-level floor to demonstrate improvements provided by the alignment.

### Cross-modality Transforms

We extended this alignment framework to compare AE latent embeddings (RNA, methylation, RPPA) against BulkFormer and pathology models. RNA, methylation, and RPPA embeddings were pre-intersected to a common 5,211-patient TCGA cohort and available at 7 candidate latent sizes (64/128/256/512/768/1024/1280). GigaPath contributed to two whole-slide embeddings built on Prov-GigaPath tile features. The first is the standard “GigaPath” 768-dim slide-level embedding from the final layer of the published slide encoder. The second is “GigaPath-attn”, a 768-dim per-case embedding we trained by attention-based multiple instance learning (MIL) pooling over each case’s tile bag, as the standard embedding classifies subtype poorly on its own.

To train GigaPath-attn, each case’s bag of 1,536-dim Prov-GigaPath tile embeddings^34^ was pooled with a single learned query vector attending over the bag through one multi-head cross-attention layer (nn.MultiheadAttention, 8 heads, 768-dim query/output, 1,536-dim key/value, attention dropout 0.1), producing one 768-dim pooled vector per case. A 2-layer MLP head (768 → 384 → n_classes, ReLU, dropout 0.3) sits on top for pooling supervision during training and was discarded afterward. One model was trained per (seed, fold) of the master assignment so the pooled embedding used downstream is never produced by a model that saw that case’s held-out label. Training used class-weighted cross-entropy (weight proportional to count to the power of -0.5), up to 1,024 randomly sampled tiles per bag per step, AdamW^52^ (lr 1e-4, weight decay 1e-2), and up to 30 epochs with early stopping.

Because these families differ in default output size, dimension matching rules were applied prior to Procrustes alignment. For flexible versus flexible comparisons involving RNA, methylation, and RPPA, models were run with 512-dimensional embeddings for the creation of Figure 5. When matching a flexible omics embedding against fixed-size BulkFormer or GigaPath models, we used the flexible side’s candidate size closest to the fixed size, breaking ties toward the larger dimension. Any remaining dimension mismatches, such as a BulkFormer checkpoint mapped against GigaPath’s 768 dimensions, were handled by zero-padding the lower-dimensional side up to the higher dimension.

GigaPath pairs were indexed by slide as opposed to patient given the presence of multiple whole-slide images (WSIs) for some patients. Thus, each covered patient’s aligned RNA/Meth/RPPA/BulkFormer embedding was broadcast onto every slide from that patient before anchor sampling and scoring. BRCA was dropped from every GigaPath/GigaPath-attn pair because its slide coverage does not support the tissue-stratified split; all other pairs retained the full set of TCGA-derived tissue groupings.

Following the identical RandomForestClassifier protocol, this configuration generated 4,500 classifiers (12 pairs x 5 seeds x 3 folds x 25 tissues) for the RNA/Meth/RPPA/BulkFormer-93M comparison at the shared 512-dim, and 6,480 classifiers (18 pairs x 5 seeds x 3 folds x 24 tissues) for the GigaPath/GigaPath-attn comparisons. Reported BA, transfer BA, and Δ Subtype Recognition (between target and source modality in target trained classifiers) for all experiments are aggregated by taking the mean over tissues and folds within each seed, then calculating the mean ± SD over the 5 seeds.

### Cross-modality FFNN comparison experiments

Target modality samples were partitioned via 10 stratified 80/20 train-test splits (one per split index, identical across seeds), with anchors drawn from each split’s training partition and transforms evaluated on each split’s held-out test partition. This mirrors the anchor learning curve split structure (see intra-cohort and gene split experiments), allowing anchor counts to be swept up to the full 80% training pool. Utilizing the TCGA RNA, RPPA intersect dataset (6142 samples), cross-modality classifiers were trained on the target modality training partition using scikit-learn’s RandomForestClassifier with default hyperparameters. This yielded 5200 classifiers for the FFNN comparison (26 cancers x 5 seeds x 10 splits x 2 target modalities x 2 data representations). Of the 5200, all 2600 input-space classifiers were used to compare two cross-modality transforms, the 400 anchor input-space transform and 4000-sample input-space FFNN, for each cancer in both directions (RNA to and from RPPA). Here, anchors were assigned using the supervised approach. Learning curve values are reported as mean ± SEM across the 5 seeds, and per-cancer values (Subtype Recognition relative to baseline) as mean ± SD across the 5 seeds (split and anchor-repeat variation is averaged out within each seed, as is cancer variation for learning curve values).

The FFNN vs rotation comparison, for each direction between RPPA and RNA, swept 23 anchor/ training set amounts (10–90 in steps of 10, 100–1000 in steps of 100, 2000-4000 in steps of 1000, and the maximum possible anchor count given the 80% training pool, 4904), randomly selected without replacement and repeated 10 times independently at each anchor count per split, evaluating the embedding-space and input-space transform across the five standard seeds using TCGA-RNA-AE-512 and TCGA-RPPA-AE-512, as 512 was the top performing latent dimensionality across both directions. For each anchor set, we additionally trained four fully-connected FFNNs with MSE as the training objective, one input-space and one embedding-space FFNN per direction (RNA to RPPA and RPPA to RNA), totalling 46000 FFNNs (23 training set sizes x 10 repeats x 10 splits x 5 seeds x 2 directions x 2 transforms). Each FFNN has two ReLU-activated hidden layers (5120 and 1024 units) followed by a linear output layer, and was trained with Adam (learning rate 1e-3, batch size 256) for 100 epochs.

The primary comparison in this experiment is between the input-space transform (encode -> align -> decode) and the input-space FFNN, as both map source-modality features to target-modality features. Unlike the input space FFNN, the input-space transform relies on AEs whose training sets include unlabeled held-out samples. Likewise, the alignment set (i.e. the anchors used to build the alignment) may overlap with the label training set, but these labels are not used in the alignment process. However, in the cross-platform transforms, the evaluation set is absent from the target AE training set, suggesting that performance does not depend on this access to unlabeled held-out data. The embedding-space FFNNs serve as a secondary comparison to the embedding-space rotation-based transform, isolating the transform itself, as both methods map the source embeddings onto the target embeddings and are evaluated in latent space. Because this embedding-space FFNN can represent the same transform as the rotation while utilizing non-linear alterations, and the rotation is constrained to preserve the geometry of the source embedding, we expect the embedding-space FFNN to outperform the embedding-space rotation. We collected Subtype Recognition, Native and Embedded Baseline Subtype Recognition, Transform Error, Alignment Error, per-sample Pearson correlation coefficient, and approximate Subtype Recognition intersection of the input-space transform and input-space FFNN (FFNN = Rotation). In collecting this intersection, we take the first crossing of the seed-averaged curves, linearly interpolating between the tested anchor amounts. Precision beyond this interpolation offers little benefit, as the true intersection is highly variable across data and anchor sets.

TCGA RNA RPPA per-cancer analysis, for each of the 2 TCGA modalities, and each of the 26 TCGA RNA cancer types, partitioned target modality samples with 10 independent stratified 80/20 train/test split calls, across the 5 standard seeds (seed varies RF training, anchor sampling, and FFNN initialization only). Within each split, baseline performance was calculated on the target modality’s held-out test-split samples. We calculated Subtype Recognition performance for the RNA to RPPA and RPPA-to-RNA input-space transform with 400 anchors and TCGA-RNA-AE-512 and TCGA-RPPA-AE-512 models, and the input-space FFNN with 4000 samples, comparing each to the baseline Subtype Recognition across 5 seeds and 26 cancer types. Because each alignment is fit on anchors pooled across all cancers and applied to every cancer, per-cancer results are not statistically independent within a split.

This RNA-RPPA FFNN comparison was then expanded to evaluate and compare performance across a broader panel of 12 cross-modality pairs, including methylation and embeddings from the RNA-seq foundation model BulkFormer (93M-parameter checkpoint, native 512-dim). This rotation-based transform and FFNNs were compared in two settings: embedding space, in which both methods map source embeddings to target embeddings and are scored against true target embeddings; and input space, in which both are scored against the measured target features. The 3 pairs targeting BulkFormer are restricted to embedding-space given the lack of a decoder for its embeddings.

Target modality samples were partitioned via 3 stratified folds (StratifiedKFold, ∼67/33 train/test). Fold membership was built once per seed and intersected per pair: on the RNA/Meth/RPPA intersect cohort (5,211 patients) in embedding space, and on the corresponding measured-data cohorts in input space (5,017 patients for the input-space FFNN; 4,992 for rotation, which additionally requires embeddings). All comparisons used TCGA-RNA-AE-512, TCGA-METH-AE-512, and TCGA-RPPA-AE-512 at the shared 512-dim, matching BulkFormer-93M’s native size; the same three autoencoders supplied the decoders used in the input-space transform.

FFNNs were trained on the same 400 anchors used for the Procrustes rotation in both spaces, drawn from each fold’s training partition, as a like-for-like comparison. FFNN architecture and training matched the RNA–RPPA FFNN comparison. The input-space FFNN maps source features directly to measured target features, with no autoencoder involved at any point. Where BulkFormer is the source of the input-space FFNN, its measured input is the raw RNA-seq profile from which its embeddings are derived.

For each of the 12 pairs, cross-modality classifiers (scikit-learn RandomForestClassifier, default hyperparameters, random_state seeded per seed/fold) were trained on the target modality’s training-fold representation, across 5 seeds x 3 folds x 25 TCGA-derived tissue groups. This yields 4,500 classifier fits per condition for each of the two embedding-space conditions (rotation and FFNN) across all 12 pairs, and 3,375 per condition for each of the two input-space conditions across the 9 pairs with a decoder, for 15,750 fits in total. Subtype Recognition values are reported as mean ± SD across the 5 seeds.

### Reproducibility

All cancer-type labels (gdan_labels.tsv) are derived from the supplemental materials from Ellrott K, et al, Cancer Cell. 2025 Feb PMID: 39753139. Scripts used for analysis and figure generation are available in the embedding-rotation repo: https://github.com/EllrottLab/embedding-rotation

**Table 1:**
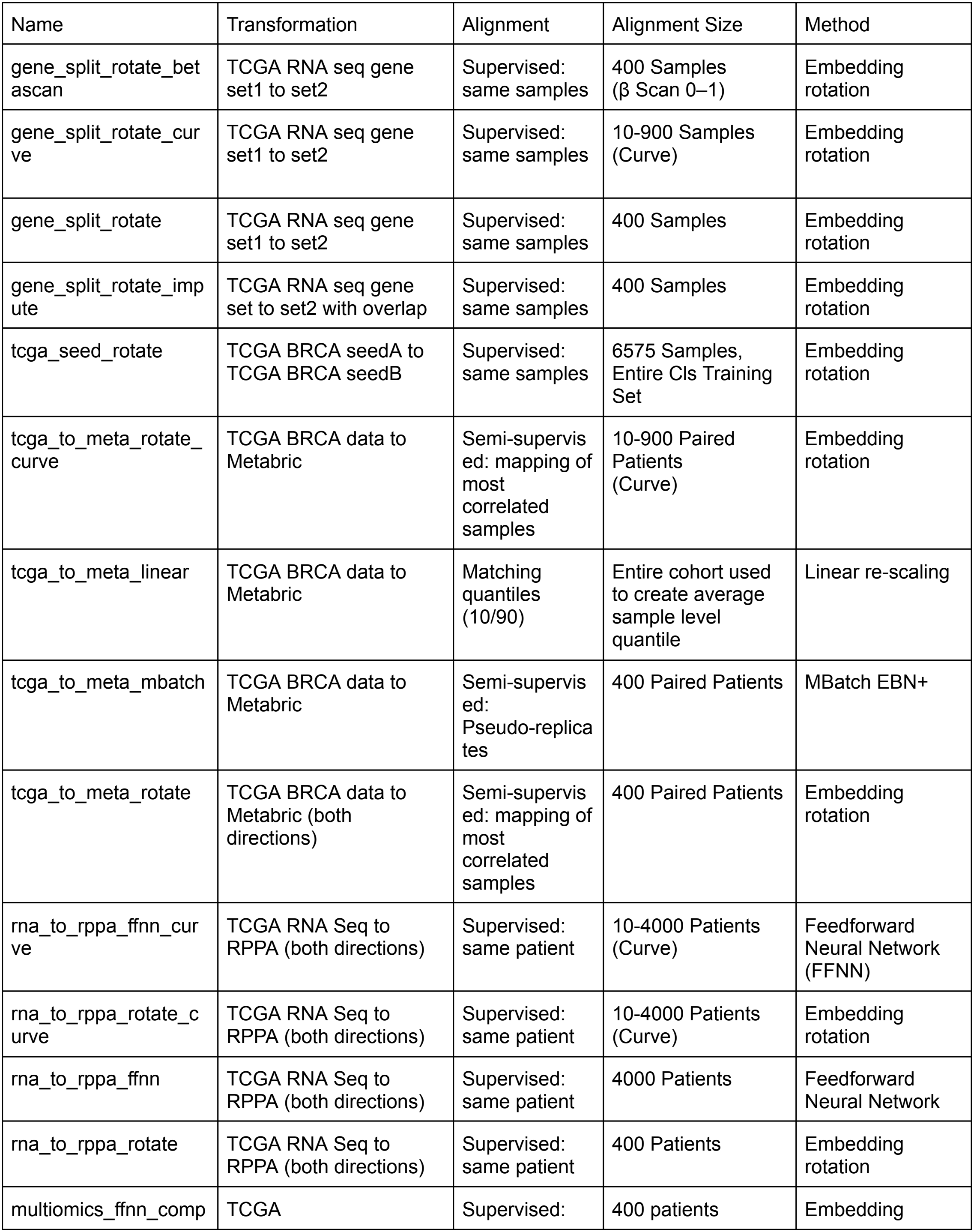
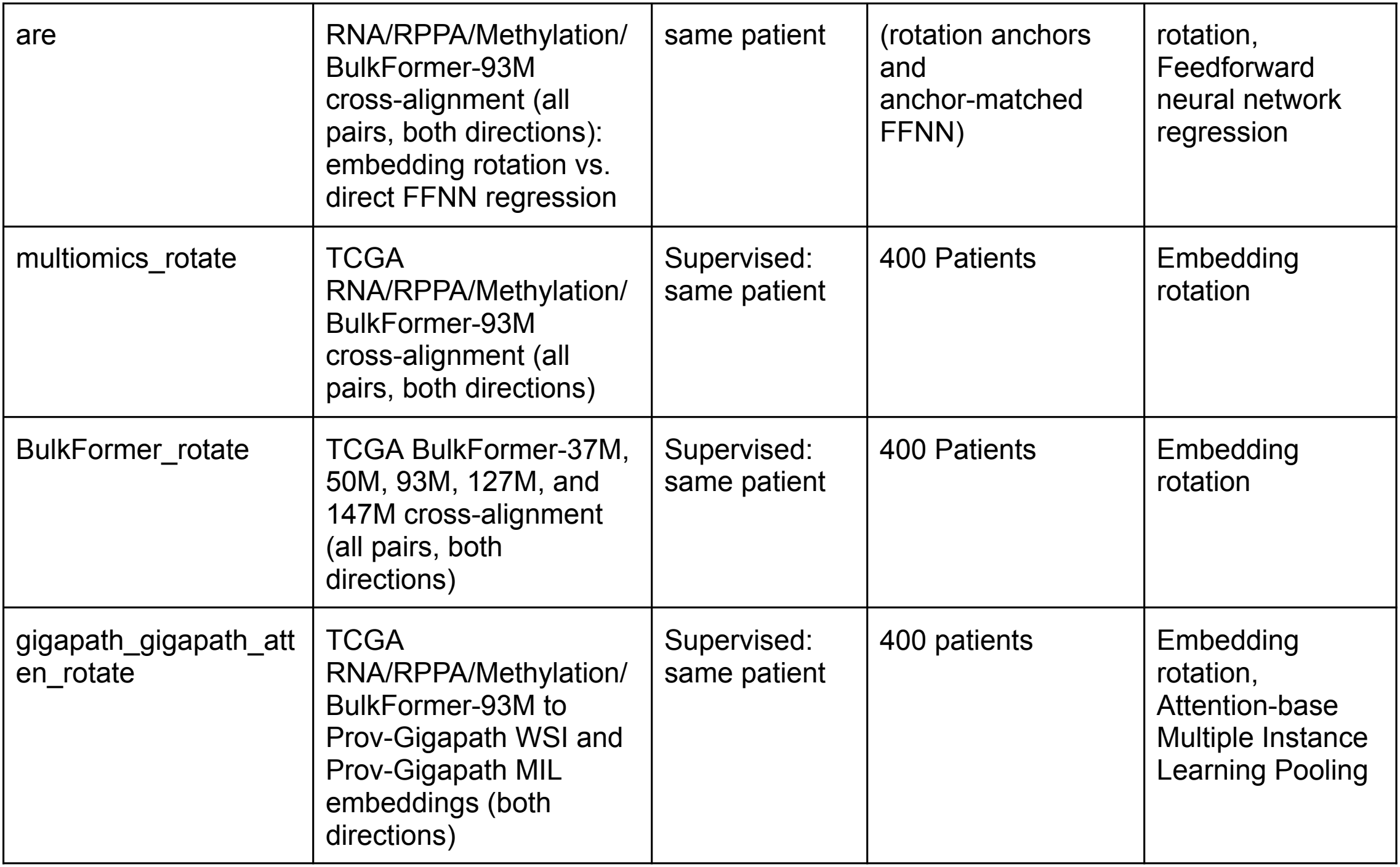
Alignment experiments.

| Name | Transformation | Alignment | Alignment Size | Method |
|---|---|---|---|---|
| gene_split_rotate_betascan | TCGA RNA seq gene set1 to set2 | Supervised: same samples | 400 Samples<br>(β Scan 0–1) | Embedding rotation |
| gene_split_rotate_curve | TCGA RNA seq gene set1 to set2 | Supervised: same samples | 10-900 Samples (Curve) | Embedding rotation |
| gene_split_rotate | TCGA RNA seq gene set1 to set2 | Supervised: same samples | 400 Samples | Embedding rotation |
| gene_split_rotate_impute | TCGA RNA seq gene set to set2 with overlap | Supervised: same samples | 400 Samples | Embedding rotation |
| tcga_seed_rotate | TCGA BRCA seedA to TCGA BRCA seedB | Supervised: same samples | 6575 Samples, Entire Cls Training Set | Embedding rotation |
| tcga_to_meta_rotate_curve | TCGA BRCA data to Metabric | Semi-supervised: mapping of most correlated samples | 10-900 Paired Patients<br>(Curve) | Embedding rotation |
| tcga_to_meta_linear | TCGA BRCA data to Metabric | Matching quantiles (10/90) | Entire cohort used to create average sample level quantile | Linear re-scaling |
| tcga_to_meta_mbatch | TCGA BRCA data to Metabric | Semi-supervised: Pseudo-replicates | 400 Paired Patients | MBatch EBN+ |
| tcga_to_meta_rotate | TCGA BRCA data to Metabric (both directions) | Semi-supervised: mapping of most correlated samples | 400 Paired Patients | Embedding rotation |
| rna_to_rppa_ffnn_curve | TCGA RNA Seq to RPPA (both directions) | Supervised: same patient | 10-4000 Patients (Curve) | Feedforward Neural Network (FFNN) |
| rna_to_rppa_rotate_curve | TCGA RNA Seq to RPPA (both directions) | Supervised: same patient | 10-4000 Patients (Curve) | Embedding rotation |
| rna_to_rppa_ffnn | TCGA RNA Seq to RPPA (both directions) | Supervised: same patient | 4000 Patients | Feedforward Neural Network |
| rna_to_rppa_rotate | TCGA RNA Seq to RPPA (both directions) | Supervised: same patient | 400 Patients | Embedding rotation |
| multiomics_ffnn_compare | TCGA RNA/RPPA/Methylation/BulkFormer-93M cross-alignment (all pairs, both directions): embedding rotation vs. direct FFNN regression | Supervised: same patient | 400 patients (rotation anchors and anchor-matched FFNN) | Embedding rotation, Feedforward neural network regression |
| multiomics_rotate | TCGA RNA/RPPA/Methylation/BulkFormer-93M cross-alignment (all pairs, both directions) | Supervised: same patient | 400 Patients | Embedding rotation |
| BulkFormer_rotate | TCGA BulkFormer-37M, 50M, 93M, 127M, and 147M cross-alignment (all pairs, both directions) | Supervised: same patient | 400 Patients | Embedding rotation |
| gigapath_gigapath_atten_rotate | TCGA RNA/RPPA/Methylation/BulkFormer-93M to Prov-Gigapath WSI and Prov-Gigapath MIL embeddings (both directions) | Supervised: same patient | 400 patients | Embedding rotation, Attention-base Multiple Instance Learning Pooling |

